# An ancient origin and a short evolutionary window for insect flight

**DOI:** 10.64898/2026.12.18.775169

**Authors:** Yingying Cui, Olivier Béthoux, Russell J. Garwood, Philip C. J. Donoghue, Davide Pisani

## Abstract

The acquisition of wings in insects has customarily been regarded as a definitive event, granting them access to aerial locomotion and henceforth contributing to their extraordinary diversity. However, the timing of this event remains debated, with the earliest unequivocal winged insects dating from the mid-Carboniferous (ca. 328–324 Ma), whereas molecular clocks predict their origin tens of millions of years earlier, questioning the actual impact of wings at the time of their appearance. Beyond absolute ages, the duration of the transition from the earliest stem-pterygote, wingless by definition, to the powered flight condition, as in crown-pterygotes, received limited attention despite its relevance to the topic. Here we date the origin of crown Pterygota and the duration of the ‘winglessness to powered flight’ window using phylogenomic data and a specifically designed taxon sample including 61 pancrustaceans and 20 fossil calibrations. Sixty-six dating analyses, using varying data, models and calibration strategies were carried out to assess results robustness. Under our preferred dating scheme, crown Pterygota originated in the early Silurian, about 437 Ma (95% credible interval, 428–446 Ma), and posterior mean ages across 66 analyses under different analytical settings (396–446 Ma) predated the oldest unequivocal fossils of winged insects by at least 65 Myr. In contrast, the potential powered flight acquisition window remained consistently short, lasting about 14 Myr, from the Late Ordovician to the early Silurian. Flight acquisition was not accompanied by accelerated molecular evolution, but was followed by increased diversification. The pre-Carboniferous fossil gap is therefore best interpreted as a taphonomic artefact.

## Introduction

The acquisition of wings is believed to represent one of the most significant evolutionary innovations in the history of life. As the first animals to evolve powered flight, insects colonised a previously unoccupied ecospace, fundamentally transforming terrestrial ecosystems^1–3^. The acquisition of wings has long been regarded as a key innovation contributing to the extraordinary diversity of insects^4,5^. Despite its evolutionary significance, the timing of this major transition remains debated^6^.

The earliest unequivocal fossils of winged insects date to the Middle-Carboniferous, approximately 328–324 million years ago (Ma)^7–10^, whereas fossil-calibrated molecular dating studies have placed the origin of crown Pterygota between approximately 440 and 370 Ma, a duarion spanning the Silurian and Devonian^6,11–16^. These estimates imply a prolonged interval during which winged insects existed but left no recognised fossil record. Does the absence of winged insects from pre-Carboniferous deposits merely reflect an absence of evidence, or does it constitute evidence of their absence? Schachat et al. (2023)^6^ challenged the plausibility of such an extended gap in the fossil record, finding little support for previously proposed explanations involving sampling and/or preservation biases. Instead, they suggested that the discrepancy might result from analytical artefacts in molecular dating, potentially compounded by heterogeneity in molecular evolutionary and diversification rates during early insect evolution. Under this interpretation, the absence of record prior to the Middle-Carboniferous would reflect a genuine absence, and the sudden appearance would mark a genuine evolutionary burst.

Uncertainty surrounding the timing of insect wing acquisition is compounded by substantial disagreement among molecular dating studies themselves^6,11–16^. Previous estimates have been derived from datasets that differ in taxon and gene sampling, phylogenetic hypotheses, fossil calibration selection and evolutionary models^17^. Because these analytical factors often vary simultaneously among studies, their individual contributions to the observed discrepancies are difficult to disentangle. Moreover, increasing the amount of molecular data does not necessarily improve the accuracy of divergence time estimates, particularly when underlying model assumptions are violated^18–20^. A systematic assessment of these factors within a common analytical framework is therefore necessary to evaluate the robustness of the molecular timescale of early insect evolution.

An additional consideration is the distinction between a clade’s origin and the acquisition of its defining features. Although the age of crown Pterygota provides a temporal constraint on the acquisition of wings, it does not directly estimate when wings were acquired^21,22^. The most recent common ancestor of crown Pterygota not only had wings but also performed powered flight. Therefore, wing acquisition is inferred to have occurred along the pterygote stem lineage, between the origin of crown Dicondylia and of crown Pterygota^12,23,24^. Constraining both ends of this lineage is therefore essential for establishing the temporal window within which powered flight evolved from directed aerial descent and then gliding, as currently assumed^25–27^, and for which demonstrative fossils are missing. A reliable estimate of this ‘winglessness to powered flight’ window (W2PF) also provides a framework for investigating the molecular and diversification dynamics associated with this event.

Here, we endeavoured to establish a timescale for early insect evolution, dating both the origin of crown Pterygota and the duration of the W2PF window using an integrative phylogenomic and palaeontological approach, and to test its robustness. We designed our selection of extant species to maximise the informativeness of otherwise well-justified fossil calibrations, spanning Pancrustacea. Within a common Bayesian framework, we systematically evaluated the sensitivity of divergence times to gene sampling, topology, substitution and clock models, calibration strategy and data partitioning. We further examined whether heterogeneity in molecular evolutionary and diversification rates could account for the discrepancy between molecular and fossil evidence. Despite considerable variation in the estimated age of crown Pterygota, the W2PF window remains remarkably short and substantially predates the earliest fossil evidence of winged insects. Our analyses challenge the notion that this prolonged gap in the fossil record is an artefact of molecular dating.

## Results

### 1. A gap of at least 65 Myr exists between the origin of crown-Pterygota and their first record

Phylogenetic analyses of three datasets (122, 332 and 537 genes) for 61 pancrustaceans (Supplementary Table 1) under site-homogeneous and site-heterogeneous models yielded broadly congruent topologies, with 51 of 58 bipartitions recovered in all six maximum-likelihood trees (Extended Data Fig. 1a, b). The topology used in the main analysis (332 genes, LG+F+C60+G4) was not rejected by approximately unbiased tests with either the 332- or the 537-gene dataset, but was rejected with the 122-gene dataset. Nevertheless, crown Dicondylia and crown Pterygota were identical in all candidate topologies (Extended Data Fig. 1c, d; Supplementary Results 1; Supplementary Tables 3, 4). Dated with 20 fossil calibrations (Supplementary Note 1) under the scheme selected first for consistency with all calibrations and then for precision (see Methods), crown Dicondylia originated in the Late Ordovician, at 450.5 Ma (95% credible interval (CrI) 442.1–459.0 Ma), and crown Pterygota in the early Silurian, at 436.8 Ma (428.4–445.6 Ma; Fig. 1). The molecular data, rather than the calibrations, determined this age: the effective prior placed crown Pterygota at 479–488 Ma, and its posterior overlapped the effective prior by only 8% (Extended Data Fig. 2; Supplementary Table 8). Crown Pterygota therefore predates the oldest unequivocal winged insect fossils (about 328–324 Ma)^7–10^ by more than 100 Myr.

**Fig. 1.**
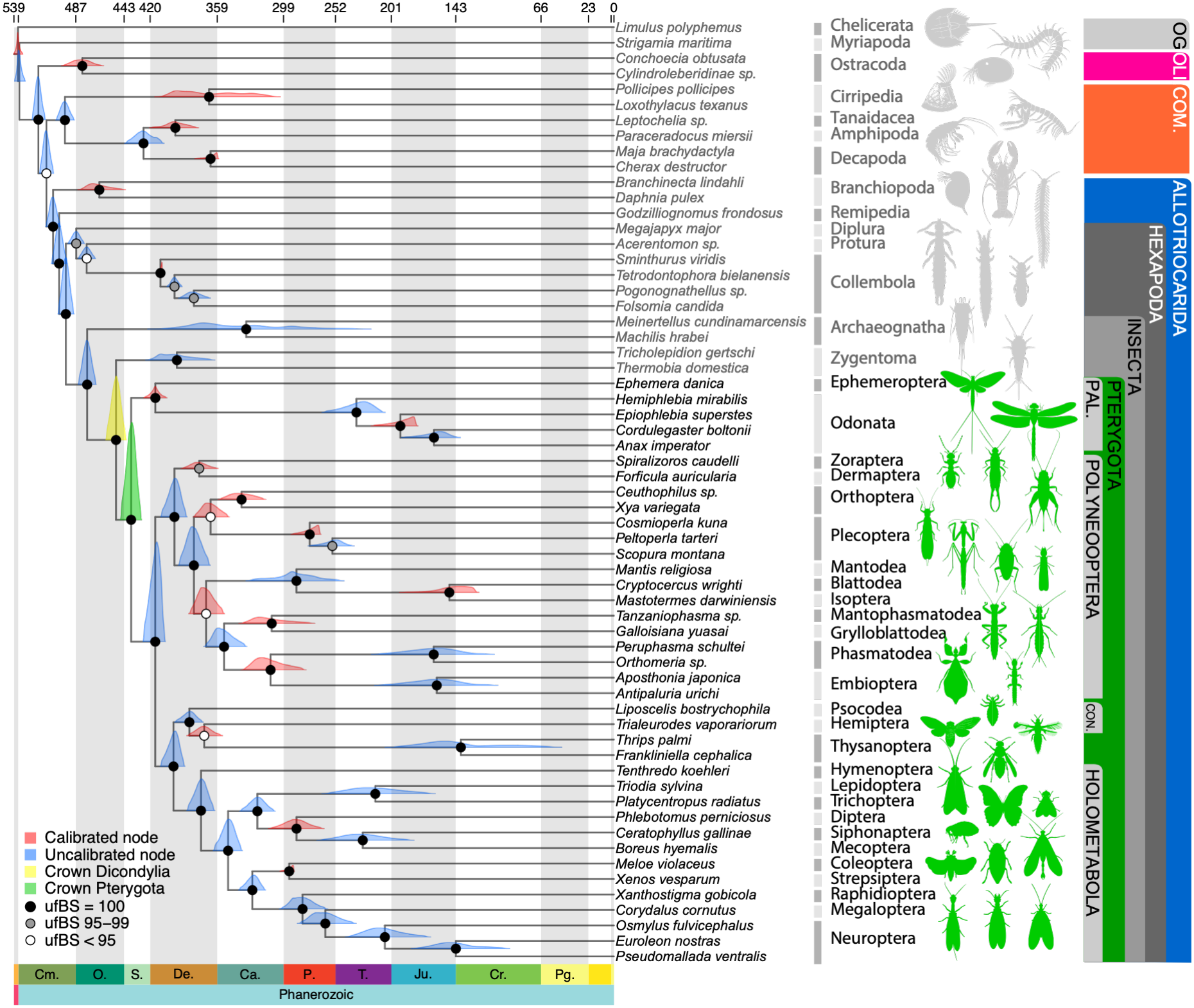
Timescale of early insect evolution. Bayesian time-calibrated phylogeny of Pancrustacea inferred in MCMCtree from the 332-gene dataset (final dating scheme; Methods). The analysis used the maximum-likelihood topology inferred under the LG+C60+G4 model and a correlated-rates relaxed clock. Node positions indicate posterior mean divergence times. Posterior density plots at the nodes show the divergence-time distributions across their 95% credible intervals. Fossil-calibrated nodes (20, including the root; Extended Data Table 1) are highlighted in light pink and other nodes in blue; the posterior distributions of crown Dicondylia (yellow) and crown Pterygota (green), which bound the wing-acquisition window (Fig. 2), are highlighted. Circles indicate ultrafast bootstrap support (ufBS) from the maximum-likelihood analysis: black, 100; grey, 95–99; white, <95. Crown Dicondylia is dated to 450.5 Ma (95% CrI 442.1–459.0 Ma) and crown Pterygota to 436.8 Ma (428.4–445.6 Ma). Silhouettes are grey for wingless lineages and green for Pterygota. Bars on the right mark higher taxa: OG, outgroups (Chelicerata and Myriapoda); OLI, Oligostraca; COM., Communostraca; PAL., Palaeoptera; CON., Condylognatha. The time scale follows the International Chronostratigraphic Chart (v2026/06).

This gap persists across 66 analyses that varied gene sampling, topology, substitution and clock models, data partitioning and calibration strategy, in which the mean age of crown Pterygota rangs from 395.5 to 445.5 Ma (Fig. 2a; Supplementary Tables 6, 9). The youngest estimates came from two kinds of analyses, neither of which is well supported: those with seven data partitions and soft fossil minima, and those imposing a maximum of 414.93 Ma on crown Pterygota. The former (395.5–400.3 Ma) placed the ages of up to eight calibrated nodes below their fossil minima (Extended Data Fig. 5; Supplementary Table 7). The latter, with a maximum based on the earliest hexapod fossils, truncated the posterior of crown Pterygota at this bound (399.4–412.0 Ma), although the molecular data favoured older ages: under a soft maximum, the posterior probability that crown Pterygota predates 414.93 Ma (0.96–0.99) exceeded that under the effective prior (0.69–0.82) (Extended Data Fig. 4b; Supplementary Table 6). Even these youngest estimates preceded the oldest winged insect fossils by at least 65 Myr.

**Fig. 2.**
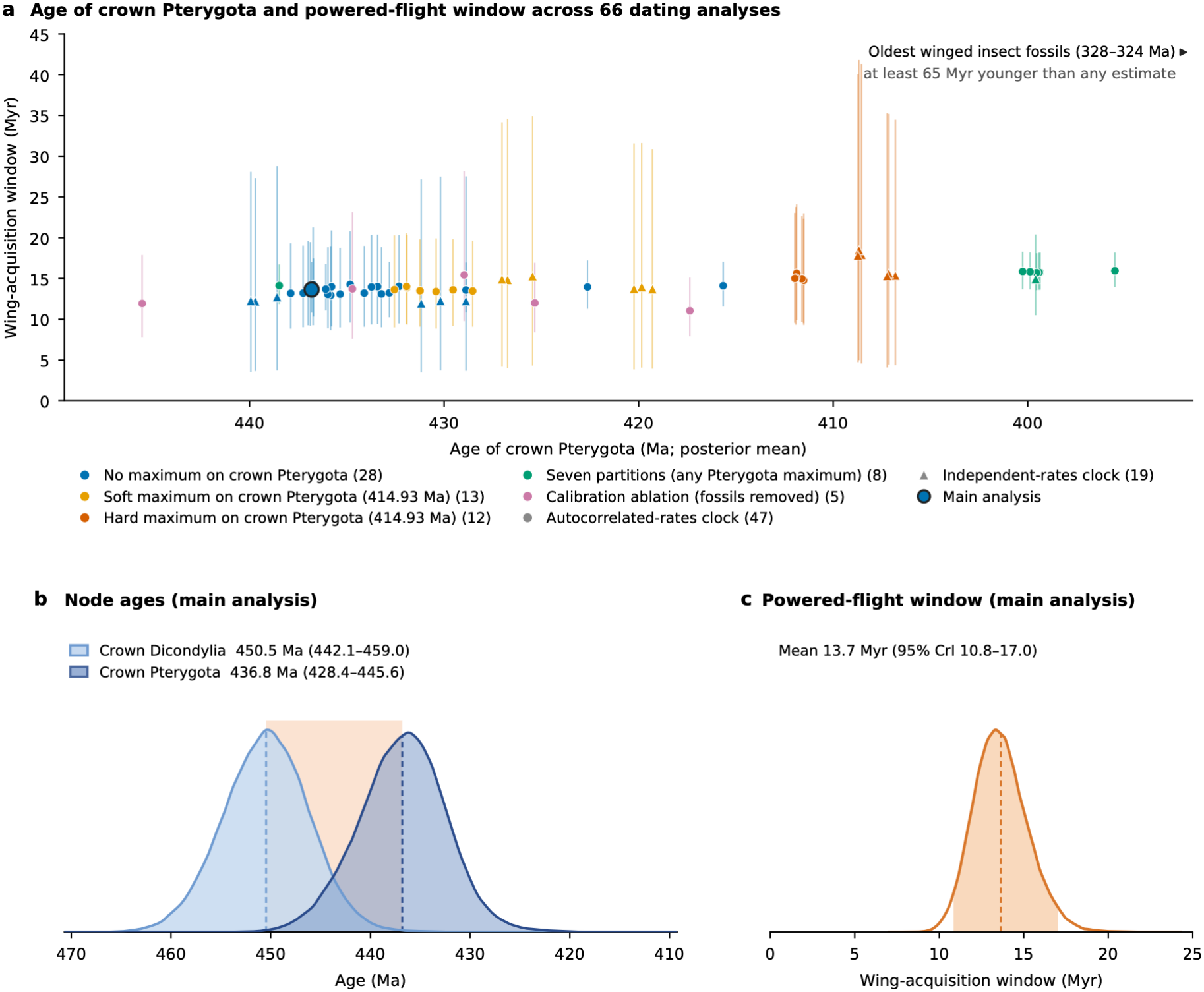
The wing-acquisition window is short and stable across dating analyses. a, Posterior mean of the window (with its 95% CrI) against the posterior mean age of crown Pterygota for 66 analyses: 61 dating analyses and 5 calibration-ablation schemes (Methods). Colours show the main group of settings, and each analysis takes the first group that applies: calibration ablation; seven partitions; hard or soft maximum on crown Pterygota (414.93 Ma); all other settings. Circles, autocorrelated-rates clock; triangles, independent-rates clock. The main analysis is outlined. The oldest winged insect fossils (328–324 Ma) are at least 65 Myr younger than any estimate. b, Posterior distributions of the ages of crown Dicondylia and crown Pterygota in the main analysis; dashed lines mark the posterior means and the shaded band spans the interval between them. c, Posterior distribution of the window in the main analysis, calculated in each posterior sample as the age of crown Dicondylia minus that of crown Pterygota; the dashed line marks the mean and the shaded area the 95% CrI.

### 2. Absolute ages estimates vary, the W2PF window duration does not

Given the single evolutionary origin of insect wings^12,23,24^, their acquisition is phylogenetically constrained to the pterygote stem lineage, between the origins of crown Dicondylia and crown Pterygota. The duration of this lineage, calculated from paired node ages in each posterior sample, was 13.7 Myr (95% CrI 10.8–17.0 Myr) in the main analysis, and placed the wing-acquisition window in the Late Ordovician to early Silurian (Fig. 2b, c). This estimate was driven by the molecular data: the effective prior on the window length was concentrated near zero (means of 5–7 Myr in analyses without a maximum on crown Pterygota), and its posterior overlapped this prior by only 11% and was 97% narrower (Extended Data Fig. 2; Supplementary Table 8).

Across the 66 analyses, absolute divergence times varied substantially, but the ages of crown Dicondylia and crown Pterygota covaried closely (Pearson’s r = 0.997; Fig. 2a). Posterior mean ages of crown Pterygota spanned 50.0 Myr (395.5–445.5 Ma), driven mainly by data partitioning, a maximum age on crown Pterygota, the clock model and the set of calibrations, whereas changing the gene set or the substitution model altered node ages by only 0.6–2.8 Myr on average (Extended Data Figs. 3–5; Supplementary Results 2–4; Supplementary Tables 5–7). The mean length of the window, by contrast, remained between 11.0 and 18.5 Myr, and its standard deviation across analyses was nearly an order of magnitude smaller than that of the age of crown Pterygota (1.4 versus 13.3 Myr; Fig. 2a; Supplementary Table 9). Even a hard maximum on crown Pterygota, which raised the prior mean of the window to 35–42 Myr, lengthened its posterior mean by only 1.7–2.2 Myr (Extended Data Fig. 4b; Supplementary Table 6). In contrast to its mean length, the precision of the window (the width of its credible interval) depended strongly on the analytical setting, mainly the clock model: credible intervals were about twice as wide under the independent-rates clock, which also gave the longest mean window (18.5 Myr, with a hard maximum on crown Pterygota) (Fig. 2a; Extended Data Fig. 3). Thus, the duration of the pterygote stem lineage is considerably more robust to analytical choices than its absolute placement in time.

### 3. The W2PF window was not accompanied by accelerated molecular evolution but was followed by increased diversification

If wing and then powered flight acquisition had been accompanied by accelerated molecular evolution, the age of crown Pterygota could be overestimated^6^. Branch-specific substitution rates, however, declined from the deepest to the most recent branches (Spearman’s ρ = 0.78 across 120 branches, rates averaged across partitions; Extended Data Fig. 6a). The pterygote stem branch, which spans the W2PF window, evolved at 1.73 times the median branch rate (75^th^ percentile), slower than the stem branches of Hexapoda (4.03), Insecta (3.15) and Dicondylia (2.12) and similar to those of Neoptera (1.75) and Holometabola (2.00) (Extended Data Fig. 6; Supplementary Results 5; Supplementary Table 10). Wing acquisition was therefore not associated with an acceleration of molecular evolution.

Diversification, by contrast, increased with the origin of wings. MEDUSA^28^ analyses of 100 posterior time trees, with one terminal per order and its described species richness, recovered a rate increase in every tree, placed at crown Pterygota (50% of trees; rate ratio 1.65) or at the adjacent crown Neoptera (50%; 1.56) but never at both (Fig. 3a; Supplementary Table 11). This increase was recovered in 85–100% of trees in each of 61 dating analyses (Extended Data Fig. 7). Further increases were nested within Holometabola (87% of trees) and Lepidoptera (94%), and decreases occurred in nowadays species-poor lineages such as Zoraptera and Xenonomia (Supplementary Results 6). Comparisons that do not depend on locating shifts^29^ gave the same picture: crown Pterygota, Neoptera and Holometabola were richer than expected for their ages under both low and high extinction (Fig. 3b, c; Supplementary Table 12), and Pterygota is far richer than its sister group Zygentoma (P = 0.00075)^30^. Hexapod diversification therefore increased once, at or shortly after the origin of powered flight, and was later amplified within Holometabola.

**Fig. 3.**
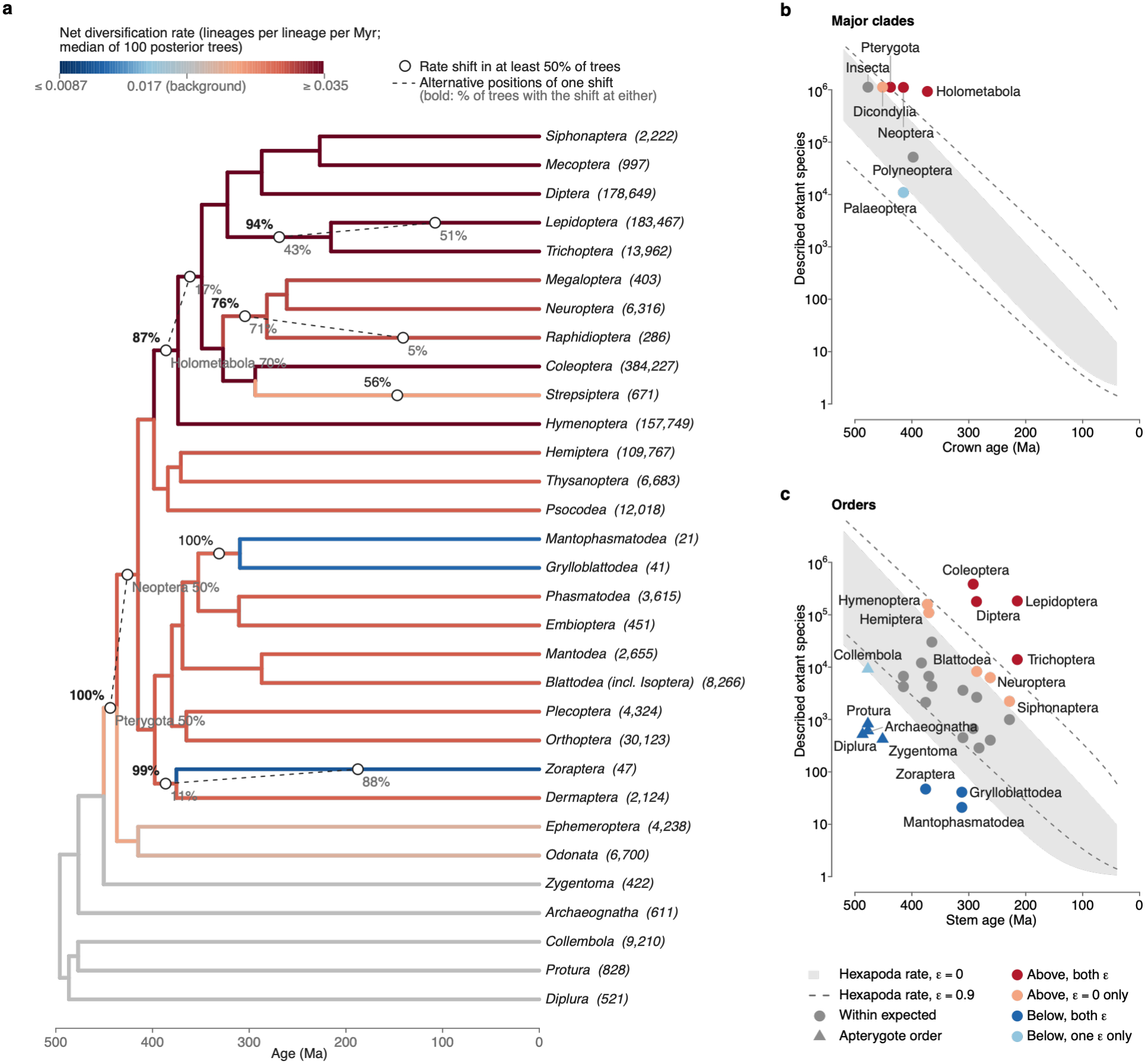
Diversification of hexapods after the origin of wings. a, Net diversification rates inferred with MEDUSA (Yule model) on 100 posterior time trees of the final dating scheme, with one terminal per order; numbers in parentheses are described extant species. Branch colours show the median rate of each branch across trees, relative to the background rate (grey). Circles mark rate shifts recovered in at least 50% of trees, with the percentage of trees. Shifts recovered on adjacent nodes in different trees, but never in the same tree, are treated as alternative positions of a single shift and joined by dashed lines; the percentage of trees with the shift at any of these positions is shown in bold, and the percentage at each position in grey. b, c, Species richness of major clades against crown age (b) and of orders against stem age (c), compared with the 95% range expected under the net diversification rate of crown Hexapoda with relative extinction ε = 0 (shaded) and ε = 0.9 (dashed lines)^29^. Colours show whether observed richness lies above or below the expected range in the majority of posterior trees under both values of ε, under ε = 0 only, or under one value only; triangles, apterygote orders. Ages are posterior medians. Rate shifts under the mixed Yule/birth–death model and in other dating analyses are given in Supplementary Table X and Extended Data Fig. 7.

## Discussion

Our results suggest that winged insects originated more than 100 Myr before their earliest fossils and that a gap of at least 65 Myr persists under every analytical setting we examined (Fig. 2a). Because the length of the W2PF window was robust and informed by the molecular data rather than the calibration priors, and because the pterygote stem lineage showed no acceleration of molecular evolution, we find no support for the view that this gap is an artefact of molecular dating^6^. The gap can be partly explained by preservation alone. New insect-bearing localities are commonly discovered through conspicuous fossils, such as dragonfly wings, recovered by non-specialists. More abundant plant remains may facilitate the detection of less conspicuous insects, although some insect-rich localities are depauperate in plants, while numerous plant-rich localities have yielded few or no insects. Insects are often abundant only in specific layers, at most a few decimetres thick, making favourable exposures essential. Therefore, assemblages dominated by medium- to small-sized remains and restricted to such narrow productive facies would be easily overlooked. Finally, much of the land where early winged insects may have occurred lies in regions that remain poorly explored paleontologically.

On the other hand, wings are among the most readily preserved insect structures and, because of their peripherally sealed configuration, are not as fragile as it may be anticipated. Moreover, stem pterygotes likely possessed long antennae and cerci, revealing of their presence despite a small size. Therefore, the complete absence of winged insects retrieved from Silurian and Devonian deposits requires explanation. We suggest that early pterygotes may have been rare or ecologically restricted, and therefore had a low probability of entering the fossil record, until their abundance increased sufficiently to be recovered, in the mid-Carboniferous^5,6,31^.

Previous molecular estimates for the origin of winged insects have differed by tens of millions of years^6,11–16^, and our analyses show why such disagreement need not undermine inferences about how fast wings evolved. Choices in calibration strategy, clock model and data partitioning moved the deep timescale as a whole, whereas the interval between crown Dicondylia and crown Pterygota, which depends primarily on relative branch lengths, remained short (Fig. 2a). Relative timing is therefore more robust than absolute timing in deep-time molecular dating, and durations may offer a more reliable basis than absolute ages for integrating molecular and fossil evidence^18^. A window of about 14 Myr implies that the morphological and developmental changes ultimately leading to powered flight, integrating pre-existing tergal and pleural structures and their developmental programmes^24,32–38^, were assembled over a surprisingly short geological interval. The acquisition of fixed winglets, regarded as the primary condition of the wing apparatus^36,39^, may have triggered strong selective pressures towards larger wing surface, allowing improved gliding performance, and the acquisition of an articulation, providing a higher degree of manoeuvrability^40,41^. Palaeoecological context may also have played a key role in this rapid transition.

Our results support the long-standing view that wings were a key innovation in insect evolution^1,42^. Diversification increased once, at crown Pterygota or at the adjacent crown Neoptera, and Pterygota is far richer than its sister group Zygentoma (Fig. 3a, b). The two placements were equally supported, so our data cannot distinguish whether the increase is associated with the origin of flight itself or with the subsequent evolution of wing folding, as in Neoptera, which allowed winged insects to exploit more concealed microhabitats^42,43^. The largest increases, however, occurred later, within Holometabola and in species-rich holometabolan orders (Fig. 3a), consistent with studies identifying complete metamorphosis as a major correlate of insect diversity^5,44,45^. Wings may thus have opened the way to insect diversification, which was then amplified by later innovations.

Our analyses used fossils only as calibrations on extant nodes; they did not incorporate fossil taxa or morphological data, and therefore cannot place Palaeozoic winged insects on the stem or crown of Pterygota. Total-evidence dating under the fossilized birth–death process, which can include such fossils directly^46–48^, is needed to test whether the earliest winged fossils are consistent with the timescale inferred here. Our diversification analyses are likewise based on extant lineages, with each order represented by a single terminal, and cannot detect the diversification and extinction of Palaeozoic groups such as Palaeodictyopterida^31,49^. In addition, the placement of the diversification increase depended on the diversification model (Supplementary Table 11), and analyses under an independent-rates clock produced wide credible intervals for the window (Fig. 2a; Extended Data Fig. 3), although its mean remained within the range of other analyses. New discoveries from Silurian and Devonian continental deposits will ultimately test the long cryptic history inferred here. Until then, the absence of winged insects from pre-Carboniferous rocks is best interpreted as an absence of evidence rather than evidence of absence.

## Methods

### Taxon sampling and transcriptomes

Taxon sampling was designed to maximize taxonomic representation and fossil calibration coverage while ensuring sufficient transcriptome completeness. Insect taxa were selected according to three criteria. First, all extant insect orders were represented by at least one species, preferentially selected from the earliest-diverging lineages within each order based on published phylogenetic studies. Second, additional species were sampled to enable the calibration of internal nodes for which reliable fossil evidence was available, following the same preference for early-diverging lineages. Third, we aimed to retain transcriptomes with at least 70% complete BUSCOs and at least 350 complete single-copy BUSCOs to ensure sufficient gene content and availability of single-copy orthologues for phylogenomic analyses. When either threshold was not met, alternative species were iteratively selected and assessed while maintaining the criteria. For non-insect taxa, reliable fossil calibrations were first identified across Pancrustacea based on Bernot et al. (2023)^50^ (Supplementary Note 1), and representative extant species were subsequently selected to enable these calibrations while satisfying the same transcriptome completeness criteria. Multiple representatives were sampled for lineages prone to long-branch artefacts, such as Collembola (four species), to subdivide long branches and to place calibrations on well-defined crown nodes.

Raw paired-end RNA-seq reads were retrieved from the NCBI Sequence Read Archive (SRA) using the SRA Toolkit v.3.2.1. Read quality was assessed using FastQC v.0.12.1^51^ followed by adapter trimming and quality filtering using fastp v.0.23.4^52^ with default settings. Filtered reads were assembled de novo using Trinity v.2.15.2^53^ with default assembly parameters. Transcriptome completeness was assessed using BUSCO v.6.0.0^54^ in eukaryotic transcriptome mode against the arthropoda_odb10 lineage dataset^55^ (dataset creation date: 8 January 2024), comprising 1,013 conserved orthologue groups.

Of the 96 transcriptomes assessed, 61 were retained for subsequent phylogenomic analyses, of which 55 (90.2%) met both BUSCO thresholds. The remaining six transcriptomes falling below one or both BUSCO thresholds were retained in the absence of suitable alternatives to preserve taxonomic representation and fossil calibration coverage. Taxonomic information, SRA accession numbers and transcriptome completeness statistics are provided in Supplementary Table 1.

### Orthologues and alignment

Amino acid sequences of complete single-copy BUSCOs were extracted from the 61 selected transcriptomes and grouped according to their BUSCO orthologue identifiers. Orthologue groups represented in at least 27 taxa (approximately 45% taxon occupancy) were retained, yielding 783 orthologue groups. Sequences within each orthologue group were independently aligned using MAFFT v.7.505^56^ with the --auto option. The resulting alignments were trimmed using trimAl v.1.5.rev0^57^ with the -automated1 option.

### Gene tree inference and filtering

Maximum-likelihood (ML) gene trees were inferred independently for the 783 trimmed amino acid alignments using IQ-TREE v.2.4.0^58^. The best-fitting substitution model for each alignment was selected using ModelFinder^59^ according to the Bayesian information criterion (BIC)^60^. Branch support values were calculated using 1,000 ultrafast bootstrap replicates^61^ and 1,000 SH-aLRT replicates^62^.

To identify and remove sequences associated with excessively long branches, the inferred gene trees and their corresponding trimmed alignments were analysed using TreeShrink v.1.3.9^63^ in per-gene mode with a significance threshold of 0.05. This procedure removed 274 sequences (0.98% of the total) across 213 orthologue groups, with all 783 orthologue groups retained. ML gene trees were subsequently re-estimated from the filtered alignments using the same settings as described above.

To minimize the potential effects of hidden paralogy and other sources of gene tree error, the re-estimated ML gene trees were screened using Clan_Check^64^ against 18 predefined clans representing well-established phylogenetic relationships (Supplementary Table 2). Clan compatibility was assessed in unrooted gene trees using the subset of constituent taxa present in each tree. A clan was considered violated when at least two of its constituent taxa were present but failed to group together to the exclusion of all other taxa. Clans represented by fewer than two taxa were treated as untestable and were not counted as violations. To assess the sensitivity of phylogenetic inference and divergence time estimation to gene filtering stringency, we generated three nested datasets by retaining orthologue groups with a maximum of two, one or zero clan violations, yielding 537, 332 and 122 orthologue groups, respectively. All three datasets were retained for subsequent phylogenomic and molecular dating analyses. All three datasets were retained for subsequent phylogenomic and molecular dating analyses. Lists of orthologue groups in each dataset will be provided in the data archive (see Data availability).

### Phylogenomic analyses

For each dataset, the filtered amino acid alignments were concatenated using custom Python scripts, with missing sequences represented by gap characters matching the length of the corresponding gene alignment. The resulting supermatrices comprised 194,802, 128,839 and 49,930 amino acid sites, with 47.21%, 49.00% and 49.35% missing data, respectively, and each included all 61 sampled taxa.

Maximum-likelihood (ML) phylogenetic analyses were performed using IQ-TREE v.2.4.0^58^, treating each supermatrix as a single unpartitioned alignment. Model selection among site-heterogeneous profile mixture models (LG+F+C10+G4 to LG+F+C60+G4)^65^ was performed using ModelFinder^59^ according to the Bayesian information criterion (BIC)^60^, LG+F+C60+G4 was selected for all three datasets and used for the ML analysis. To assess the sensitivity of phylogenetic inference to substitution model choice, additional ML analyses were performed under the site-homogeneous LG+G4 model^66^ for each dataset (Extended Data Fig. 1a).

Branch support was assessed using 1,000 ultrafast bootstrap (UFBoot) replicates^61^ for all analyses. For analyses under LG+G4, branch support was additionally assessed using 1,000 SH-like approximate likelihood ratio test (SH-aLRT) replicates^62^. For analyses under LG+F+C60+G4, bootstrap trees were further optimized by nearest-neighbour interchange (NNI) using the --bnni option to reduce the risk of overestimating branch support under model violations.

Topological congruence among the six ML trees and an alternative topology adapted from Misof et al. (2014)^12^ was assessed using pairwise unrooted Robinson–Foulds (RF) distances^67^ (Extended Data Fig. 1b). Shared and conflicting bipartitions were identified to characterise topological variation across datasets and substitution models. To compare support for alternative phylogenetic relationships, the frequency of each candidate bipartition^68^ was calculated directly from the sets of 1,000 unconstrained UFBoot trees generated under LG+F+C60+G4 for each dataset using custom Python scripts. Bootstrap support was mapped onto alternative topologies using the same set of bootstrap replicates for each dataset, allowing direct comparisons of support for conflicting bipartitions (Extended Data Fig. 1d; Supplementary Table 3). Bipartitions with UFBoot support of at least 95^61^ were considered strongly supported.

### Topology tests

To evaluate the topology used in the main analysis, we compared seven candidate topologies with approximately unbiased (AU) tests^69^ in IQ-TREE v.2.4.0^58^. The candidates were the maximum-likelihood trees inferred from the 122-, 332- and 537-gene datasets under the LG+G4 and LG+F+C60+G4 models, and a topology in which relationships among orders followed Misof et al. (2014)^12^, with relationships within orders as in our trees. Each dataset was tested against all seven candidates under the LG+F+C60+G4 model with 10,000 resamplings using the RELL method^70^; Kishino–Hasegawa, Shimodaira–Hasegawa and expected-likelihood-weight tests were computed at the same time (Extended Data Fig. 1c; Supplementary Table 4). Topologies with p-AU < 0.05 were considered rejected. The bipartitions differing from the main-analysis topology were identified by their taxon content.

### Fossil calibrations

A total of 20 fossil calibrations were used for divergence time estimation, including seven outside Insecta and 13 within Insecta. Detailed justifications for fossil selection, phylogenetic placement and age determination are provided in Supplementary Note 1. Numerical ages of stratigraphic boundaries were standardized against the International Chronostratigraphic Chart^71^.

Minimum ages were based on the oldest reliably dated and phylogenetically placed fossil relevant to each calibrated node and conservatively set to the youngest plausible age of the fossil-bearing deposit^72^. In the main analysis, minimum ages were implemented as effectively hard bounds (pL = 10⁻³⁰⁰ in MCMCtree)^73^, as the corresponding lineages must have originated by the time represented by these fossils; soft minimum bounds (pL = 0.025) were compared in the sensitivity analyses. Maximum ages were generally implemented as soft bounds (pU = 0.025) to account for the incompleteness of the fossil record (see Sensitivity analyses).

Given the central focus of this study on the timing of insect ‘winglessness to powered flight’ window (W2PF), we left crown Pterygora itself was uncalibrated in the main analysis, and we then specifically assessed the sensitivity of divergence time estimates to alternative maximum age constraints on crown Pterygota. Additional fossil calibration ablation analyses were conducted to evaluate the influence of individual fossil calibrations on divergence time estimates (see Sensitivity analyses; Extended Data Fig. 4c; Supplementary Table 6).

### Bayesian molecular dating

Divergence times were estimated using MCMCtree in PAML v.4.10.8.iq2mc^74^ under the approximate likelihood method^75^. Following the IQ2MC workflow^76,77^, maximum-likelihood branch lengths, gradient vectors and Hessian matrices were estimated on fixed topologies (-te) using IQ-TREE v.3.1.1 with the --dating mcmctree option under the specified amino acid substitution models. For partitioned analyses, these quantities were estimated independently for each partition, and the resulting Hessian files were combined for input into MCMCtree. Consistency of taxon identities and phylogenetic topologies between the calibrated trees and the corresponding IQ2MC outputs was verified. Branch-length correspondence was further assessed for the main (three-partition), two-partition and seven-partition analyses by comparing maximum-likelihood branch lengths with those implied by posterior estimates of branch-specific substitution rates and divergence times. These were highly correlated across all branches in all partitions (Pearson’s r ≥ 0.994; slopes 0.99–1.01).

Unless otherwise specified, divergence times were estimated under the autocorrelated-rates relaxed-clock model^78,79^. Gamma–Dirichlet priors^80^ were assigned to the substitution rates and rate-drift parameters (σ²) of the partitions, with gamma distributions G(2, 2) and G(1, 10) on their respective overall means. Data-informed priors on the mean substitution rate were used in selected sensitivity analyses and in the final dating scheme (see Stage III; Supplementary Table 7), with all other prior settings unchanged (see Stepwise sensitivity analyses). A birth–death process with birth and death rates λ = μ = 1 and a sampling fraction of ρ = 0.5 was used to specify the time prior conditional on the fossil calibrations^81^. Time was measured in units of 100 Myr.

For each posterior analysis, at least two independent MCMC chains were run with a burn-in of 20,000 iterations. Samples were collected every 100 iterations, yielding 200,000 posterior samples per chain for most analyses and 50,000 samples per chain for the partitioning sensitivity analyses, including the final dating scheme (Supplementary Table 9). Because calibration densities interact with one another and with the birth–death prior on uncalibrated nodes, and because every node must be younger than its ancestor, the marginal prior on node ages used by the analysis—the effective prior—can differ substantially from the specified calibration densities and assigns ages to nodes that carry no calibration^82,83^. We therefore obtained the effective prior for each calibration scheme by running MCMCtree with the same tree, calibrations and clock settings but without sequence data (usedata = 0), and assessed the influence of the molecular data by comparing posterior with effective prior distributions (Extended Data Fig. 2; Supplementary Table 8). For each node, we quantified this influence with two measures: the overlap between the prior and posterior densities (overlapping coefficient; 0, no overlap; 1, identical distributions)^84,85^, and prior contraction, 1 − Var(posterior)/Var(prior), where values close to 1 indicate that the posterior is much narrower than the prior^86^. Convergence and mixing were assessed using custom Python scripts by calculating the effective sample size (ESS) and the Gelman–Rubin potential scale reduction factor (R̂)^87^ for all node ages. ESS was estimated separately for each chain using an autocorrelation-based initial positive sequence approach^88^ and summed across chains. ESS ≥ 200 and R̂ ≤ 1.05 were used as convergence criteria; all analyses met these criteria (minimum ESS 632; maximum R̂ 1.006; Supplementary Table 9). Posterior samples from the two chains were combined after convergence, and divergence times are reported as posterior means and 95% equal-tailed credible intervals.

We defined the ‘winglessness to powered flight’ window (W2PF) as the temporal interval corresponding to the pterygote stem lineage, that is, the time between the origin of crown Dicondylia (the divergence of Pterygota from Zygentoma) and the origin of crown Pterygota. Given that wings are a synapomorphy of Pterygota and are absent in Zygentoma and other ancestrally wingless hexapod lineages, we inferred that wings were acquired along this stem lineage. For each MCMC posterior sample, we subtracted the age of crown Pterygota from that of crown Dicondylia and summarised the resulting posterior distribution of differences using its mean and 95% equal-tailed credible interval. Calculating the difference within each posterior sample accounts for the posterior correlation between the two node ages, rather than treating their marginal age estimates independently.

### Stepwise sensitivity analyses

#### Stage 1: Robustness to dataset, topology and models

The 332-gene dataset and its maximum-likelihood (ML) topology were selected for the main dating analyses because this topology contained the fewest poorly supported nodes (5 of 58 bipartitions with UFBoot support below 95%, compared with 11 and 8 for the 122- and 537-gene topologies; Supplementary Table 3). To assess the robustness of divergence time estimates to dataset composition, phylogenetic topology and model assumptions, we analysed all three gene datasets (122, 332 and 537 genes) under two topologies: the dataset-specific ML topology inferred under LG+F+C60+G4 and a common fixed topology constructed according to the phylogenetic relationships reported by Misof et al. (2014)^12^. All trees included the same 61 taxa and were rooted with the chelicerate Limulus polyphemus.

We conducted a factorial set of 12 dating analyses under the site-homogeneous LG+G4 substitution model, combining three gene datasets, two topologies and two relaxed-clock models (autocorrelated and independent rates). To further assess sensitivity to across-site compositional heterogeneity, each dataset–topology combination was additionally analysed under the site-heterogeneous LG+F+C60+G4 model using the autocorrelated-rates clock, yielding six additional analyses (Extended Data Fig. 3; Supplementary Table 5).

All 18 analyses at this stage used unpartitioned alignments and a gamma prior G(2, 2) on the mean substitution rate (mean of 1 substitution per site per 100 Myr). Non-root fossil calibrations were implemented using soft minimum and maximum age bounds, with a probability of 0.025 assigned to each tail of the calibration density. The root was constrained by a soft minimum age of 514 Ma and a hard maximum age of 539.4 Ma. No direct age constraint was imposed on crown Pterygota. Calibrations were applied only where the calibrated clade was monophyletic in the topology analysed. Where two calibrations with the same minimum age corresponded to the same node, only one was retained. Consequently, the number of calibrated nodes, including the root, ranged from 18 to 20 among topologies (Supplementary Note 1; Supplementary Table 5).

#### Stage 2: Sensitivity to fossil calibration settings

To assess sensitivity to a direct maximum age constraint on crown Pterygota, we tested a candidate maximum of 414.93 Ma, corresponding to the oldest age within the uncertainty range of the lower boundary of the Pragian (413.02 ± 1.91 Ma; International Chronostratigraphic Chart, v2026/06). The earliest known hexapod fossils (e.g. *Leverhulmia mariae*)^89^ occur in this stage, whereas no unequivocal pterygote fossils are known from this stage or older deposits^90^. This maximum therefore represents the hypothesis that crown Pterygota did not originate before the earliest known hexapod-bearing terrestrial deposits. We repeated the 12 LG+G4 analyses described above, imposing this maximum on crown Pterygota as either a soft bound (pU = 0.025) or an effectively hard bound (pU = 10⁻⁶). Together with the corresponding analyses without a direct age constraint on crown Pterygota, this yielded 36 dating analyses (Extended Data Fig. 4b; Supplementary Table 6).

To assess sensitivity to the specification of fossil calibration bounds, we conducted additional analyses using the unpartitioned 332-gene dataset and its ML topology under LG+G4 and the autocorrelated-rates clock model. The effect of the root maximum age constraint was examined by replacing the hard maximum bound of 539.4 Ma (*p*U = 0) with a soft bound (*p*U = 0.025), both with and without a soft maximum age constraint on crown Pterygota (Extended Data Fig. 4a; Supplementary Table 6). We further assessed sensitivity to fossil minimum age bounds by comparing soft minima (*p*L = 0.025) with effectively hard minima (*p*L = 10⁻³⁰⁰) across all 20 calibrated nodes, including the root. Both analyses used soft maximum age bounds, no direct age constraint on crown Pterygota, and the data-informed rate prior G(2, 14) (see below) (Extended Data Fig. 5; Supplementary Table 7). All other settings were held constant within each comparison.

To evaluate the dependence of divergence time estimates on the fossil evidence used for calibration, we conducted seven calibration ablation analyses based on the unpartitioned 332-gene ML analysis with the original calibration bounds and rate prior G(2, 2). Specifically, we (i) retained only non-insect calibrations; (ii) retained insect calibrations and the root calibration; (iii) retained only the root calibration; (iv) removed the Collembola calibration; (v) removed the two calibrations associated with Palaeoptera (crown Palaeoptera and crown Odonata); (vi) removed all calibrations within Neoptera; and (vii) retained only the root and Collembola calibrations. These schemes retained between one and 19 of the original 20 calibrated nodes. The phylogenetic topology, substitution model, clock model, rate priors and age bounds of the retained calibrations were held constant across analyses (Extended Data Fig. 4c; Supplementary Table 6). Corresponding prior-only analyses were conducted to assess how the removal of fossil calibrations affected the effective marginal prior distributions of divergence times (Extended Data Fig. 2; Supplementary Table 8).

#### Stage 3. Partitioning and fossil consistency

Using the 332-gene dataset, we optimised the partitioning scheme with ModelFinder in IQ-TREE v.2.4.0 (MFP+MERGE), starting with individual genes as partitions under an edge-linked proportional branch-length model. Model selection and partition merging were based on the Bayesian information criterion (BIC)^60^, using the fast relaxed clustering algorithm. The resulting 40 subsets were grouped according to their total tree lengths, calculated by pruning taxa without sequence data for each subset from the shared ML tree and scaling the remaining branch lengths by the corresponding partition-specific rate multiplier. Seven bins were defined using tree-length boundaries of 0, 7, 10, 13, 15, 18, 25 and 50 substitutions per site and numbered 1–7 in order of increasing tree length.

To assess sensitivity to the number of partitions, we constructed three additional schemes by merging adjacent bins: four partitions (bins 1, 2–3, 4–5 and 6–7), three partitions (bins 1–2, 3–5 and 6–7) and two partitions (bins 1–5 and 6–7). To assess sensitivity to the grouping strategy, we also generated four- and seven-partition schemes by randomly shuffling whole genes (seeds: 20261206 and 20261209, respectively) and sequentially assigning each gene to the partition with the smallest cumulative alignment length. All schemes retained the complete 332-gene alignment, with all 61 taxa represented in each partition. Branch lengths, gradient vectors and Hessian matrices were estimated independently for each partition under LG+G4 on the fixed 332-gene ML topology using the IQ2MC workflow in IQ-TREE v.3.1.1.

Data-informed rate priors were specified separately for each partitioning scheme. For each partition, the mean substitution rate was approximated by dividing the mean distance from the outgroup attachment node to all tips of the ML tree by an assumed root age of 530 Ma (5.3 time units), expressing rates in substitutions per site per 100 Myr. The unweighted mean of these rates across partitions (r̄) was used to specify a gamma prior G(2, β) on the overall mean substitution rate, with β calculated by rounding 2/r̄ to the nearest integer (Supplementary Table 7). Unless otherwise specified, all partitioning schemes were analysed under the autocorrelated-rates clock model with the scheme-specific data-informed rate prior and soft minimum and maximum age bounds (pL = pU = 0.025) at all 20 calibrated nodes, including the root.

Sensitivity to the rate prior was assessed by comparing the original G(2, 2) prior with the data-informed priors G(2, 14) and G(2, 17) for the unpartitioned and seven-partition analyses, respectively. Additional sensitivity analyses using the seven-partition scheme compared hard (pU = 0) and soft (pU = 0.025) maximum age bounds on the root under G(2, 2), and autocorrelated- and independent-rates clock models under G(2, 17). We also compared soft (pL = 0.025) and effectively hard (pL = 10⁻³⁰⁰) minimum age bounds across all 20 calibrated nodes (including the root) for the unpartitioned and two-, three-, four- and seven-partition analyses. All other model and calibration settings were held constant within each of these comparisons. No direct age constraint was imposed on crown Pterygota in any of these analyses (Supplementary Table 7).

Fossil calibration consistency was assessed by comparing posterior mean ages and 95% equal-tailed credible intervals with the specified minimum and maximum age bounds at all 20 calibrated nodes. We recorded the numbers of nodes with posterior mean ages or entire credible intervals outside the calibration bounds and calculated the posterior probabilities of ages falling below the minimum or above the maximum age bounds (Extended Data Fig. 5c, d). Estimation precision was assessed using the mean width of the 95% credible intervals across all 60 internal nodes and the interval widths for crown Insecta, crown Pterygota and the wing-acquisition window (Extended Data Fig. 5b).

In selecting the final dating scheme, we prioritised consistency with fossil calibrations over estimation precision, applying two criteria to each analysis (partitioning scheme × type of minimum bound). Analyses with soft minimum bounds were excluded if the entire 95% credible interval of any calibrated node fell below its fossil minimum; analyses with effectively hard minimum bounds, which cannot fall below the minima, were excluded if the posterior mean age of any calibrated node exceeded its maximum bound. Among the remaining analyses, we selected the one with the greatest overall estimation precision: three rate-based partitions with effectively hard minimum bounds (Supplementary Results 4; Extended Data Fig. 5; Supplementary Table 7).

### Molecular evolutionary rates

Branch-specific rates were sampled by rerunning the final dating analysis with print = 2 in MCMCtree; for each branch and partition we summarised the posterior mean rate, its 95% credible interval and its rank among all branches across 20,000 posterior samples. To summarise rates across partitions, which differ several-fold in overall rate, each branch rate was divided by the mean rate of its partition within each posterior sample, and these relative rates were averaged across the three partitions; credible intervals and ranks of this combined rate were obtained in the same way. Rates on the stem branches of key clades are reported as multiples of the median rate across all branches. Because branches share ancestry and rates are autocorrelated under the clock model, correlations between rate and branch age are reported descriptively, without significance tests (Extended Data Fig. 6; Supplementary Table 10).

### Diversification analyses

#### Species richness and time trees

The number of described extant species in each hexapod order was compiled from the Catalogue of Life (COL, version 2026-10-16 XR)^91^, with termites (Isoptera) included in Blattodea (Supplementary Table 12). Each order was represented by a single terminal in time trees pruned from the final dating analysis with ape v.5.8.1^92^. To account for uncertainty in divergence times, we drew 100 evenly spaced samples from the combined posterior distribution of the two MCMC chains and constructed a time tree from the node ages of each sample. Crown ages of orders represented by two or more terminals are reported as posterior means and 95% credible intervals (Supplementary Table 12).

#### Shifts in diversification rate

Shifts in net diversification rate were inferred with MEDUSA^28^, as implemented in geiger v.2.0.11^93^, on each of the 100 posterior time trees (Fig. 3a). We used the pure-birth (Yule) model; allowed shifts to be placed on stems or nodes (cut = “both”); selected models by AICc; and removed shifts that no longer improved the model fit after the addition of later shifts (stepBack = TRUE). Under the mixed model, in which each rate regime follows either a Yule or a birth–death process, the extinction fraction of all birth–death regimes was estimated at or near its upper bound (ε = 0.97–1.00, median 0.999), which we consider biologically implausible; results under the mixed model are given in Supplementary Table 11. Geiger’s medusa function checks that a candidate shift does not produce an empty rate regime when the shift is placed on a stem but not when it is placed on a node; in one posterior tree this caused the analysis to fail. We added the same check for node placements, which left the results of all other trees unchanged (verified by refitting). For each shift we recorded the percentage of trees in which it was recovered, its net diversification rate and its rate ratio, defined as the rate of the new regime divided by that of the ancestral regime, that is, the first different regime encountered from the shift towards the root. Some shifts were recovered on adjacent nodes in different trees: in the same direction, on the same ancestor–descendant path and never in the same tree. We treated these as alternative positions of a single shift and report the percentage of trees with the shift at any of these positions, as well as at each position. Rates and rate ratios are summarised as medians and 2.5–97.5% quantiles across trees. To assess the sensitivity of these inferences to divergence-time estimation, the same procedure was applied to 100 posterior time trees from each of 61 dating analyses (all analyses of Stages I–III; Supplementary Table 9; Extended Data Fig. 7).

#### Species richness relative to expectation

Whether clades were more or less species-rich than expected under a background diversification rate was assessed following Magallón & Sanderson^29^. For each posterior tree, we calculated the 95% range of species richness expected for a crown clade (crown.limits in geiger) or, for orders represented by a single terminal, for a stem lineage (stem.limits) of the given age, and recorded the percentage of trees in which observed richness fell above or below this range (Fig. 3b, c; Supplementary Table 12). Two background rates were used: the rate of the MEDUSA background regime in each tree (ε = 0), and the net diversification rate of crown Hexapoda estimated from its age and total species richness (bd.ms) under ε = 0 and ε = 0.9. Because Pterygota contains 99.0% of described hexapod species, the latter background is not independent of the pterygote result.

#### Sister-group comparisons

Species richness of sister groups, which are of equal age, was compared with the test of Slowinski & Guyer^30^: under equal diversification rates, the probability that the less diverse of two sister clades comprising N species in total contains r or fewer species is 2r/(N − 1). Sister-group relationships were confirmed on the dated tree before testing (Supplementary Results 6).

## Acknowledgements

This work was carried out using the computational facilities of the Advanced Computing Research Centre, University of Bristol. Y.C. acknowledges funding from the European Union’s Horizon Europe research and innovation programme under the Marie Skłodowska-Curie grant agreement No. 101151570.

## Author contributions

Y.C. and O.B. designed the taxon sampling and compiled the fossil calibrations; Y.C. performed the analyses and wrote the manuscript with input from all authors; O.B., R.G., D.P. and P.D. supervised the project and contributed to the study design and the interpretation of results. All authors reviewed and approved the final manuscript.

## Data availability

Accession numbers for all genome and transcriptome data analysed are listed in Supplementary Table 1. Results underlying the figures are provided in Supplementary Tables 1–12. Sequence alignments, phylogenetic trees, MCMCtree control files and posterior summaries will be deposited in Zenodo upon publication and are available from the corresponding author upon reasonable request.

## Code availability

Custom scripts, including a patch for the MEDUSA implementation in geiger v.2.0.11, will be deposited in a public repository (GitHub, archived on Zenodo) upon publication and are available from the corresponding author on request.

## Extended Data Figures and Figure Legends

**Extended Data Fig. 1.**
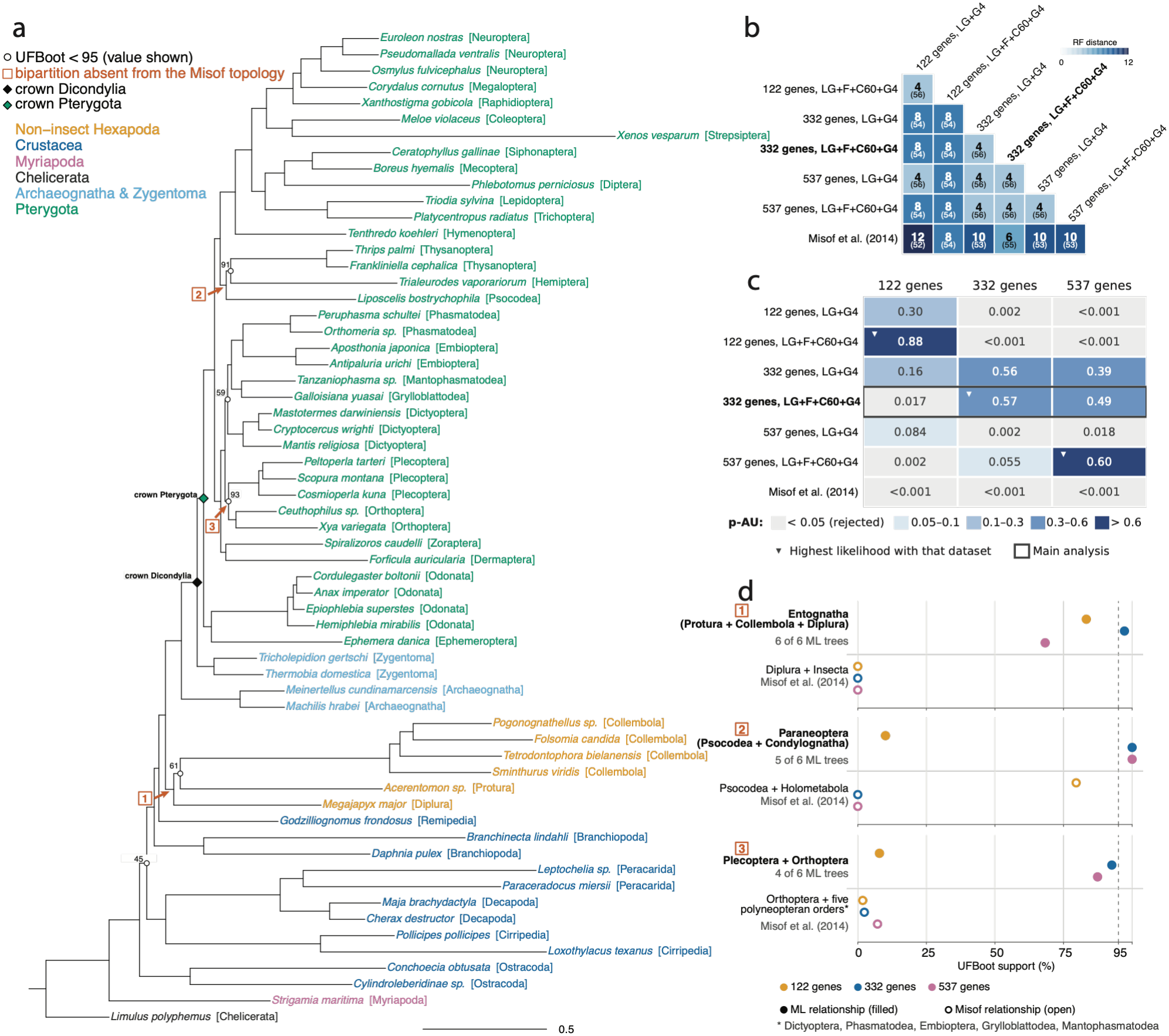
Phylogenomic relationships of insects and their support. a, Maximum-likelihood (ML) tree inferred from the 332-gene data set under LG+F+C60+G4, which was used as the topology for divergence-time estimation. The tree is rooted with Chelicerata (Limulus polyphemus); the branch between Chelicerata and Mandibulata is split equally for display. Open circles mark branches with ultrafast bootstrap support (UFBoot; 1,000 replicates) below 95, with values shown; all other branches received UFBoot ≥ 95. Numbered squares mark the three bipartitions absent from the topology of Misof et al. (2014) (see d). Diamonds mark crown Dicondylia and crown Pterygota. Tip colours indicate major groups; winged insects (Pterygota) are shown in green. Scale bar, 0.5 amino acid substitutions per site. b, Pairwise unrooted Robinson–Foulds (RF) distances between the ML topologies inferred from the 122-, 332- and 537-gene data sets under LG+G4 and LG+F+C60+G4 and the topology of Misof et al. (2014). Numbers in parentheses give the number of shared bipartitions out of 58. The topology used for divergence-time estimation is shown in bold. c, Approximately unbiased (AU) tests of the seven candidate topologies against each data set (LG+F+C60+G4; 10,000 RELL replicates). The topology used for divergence-time estimation is not rejected by the 332- and 537-gene data sets (p = 0.568 and 0.493) but is rejected by the 122-gene data set (p = 0.017); the topology of Misof et al. (2014) is rejected by all three. d, UFBoot support for the three relationships in which the ML topologies differ from the topology of Misof et al. (2014), numbered as in a, calculated from the 1,000 LG+F+C60+G4 bootstrap trees of each data set (with bootstrap trees optimized by nearest-neighbour interchange, --bnni). Filled circles, relationships in the ML topologies, with the number of the six ML topologies that contain them; open circles, the conflicting relationships in the Misof topology. *Dictyoptera, Phasmatodea, Embioptera, Grylloblattodea and Mantophasmatodea. Values for b and d are given in Supplementary Table 3, and for c in Supplementary Table 4.

**Extended Data Fig. 2.**
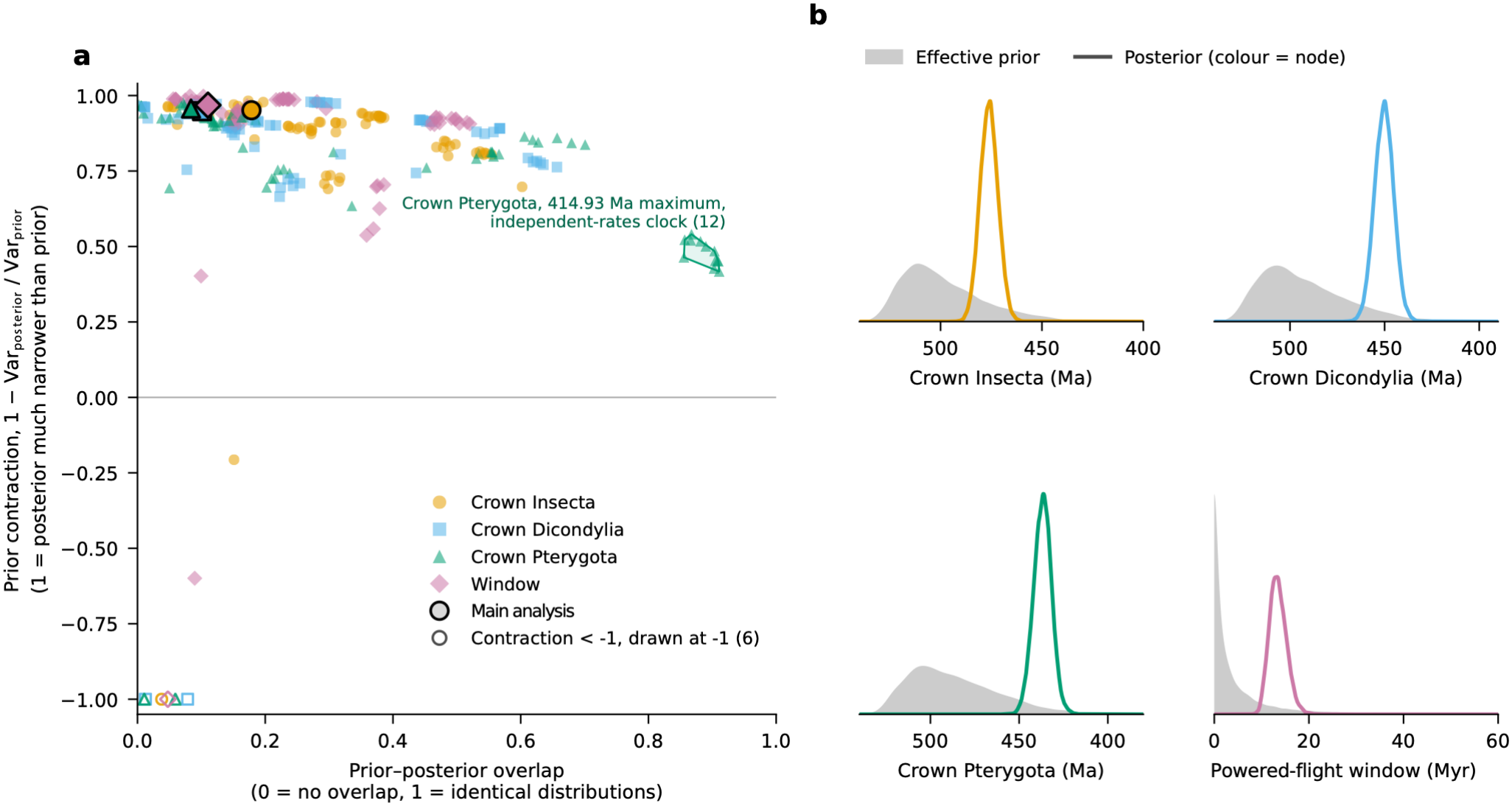
Effective priors versus posteriors across all dating and calibration-ablation analyses. a, Prior–posterior overlap (overlapping coefficient of the two densities) against prior contraction (1 − posterior variance / prior variance) for crown Insecta, crown Dicondylia, crown Pterygota and the wing-acquisition window in each of 68 analyses (61 dating analyses and 7 calibration-ablation schemes). Effective priors were obtained by running MCMCtree without sequence data for each set of calibrations (Methods). Low overlap and high contraction indicate posteriors informed by the molecular data rather than by the calibration priors. The main analysis is outlined (overlap 0.08–0.18; contraction 0.95–0.97). The cluster at high overlap and intermediate contraction corresponds to crown Pterygota in analyses that combine a maximum of 414.93 Ma with an independent-rates clock. Negative contraction (posterior wider than the effective prior) occurred only in two ablation schemes lacking insect calibrations, in which the effective priors were narrow and close to the root; contraction values below −1 are drawn at −1 as open symbols. b, Main analysis (three rate-based partitions, hard fossil minima, soft root maximum, no maximum on crown Pterygota, autocorrelated rates): effective prior (grey) and posterior (line) for the same four quantities. Densities are kernel density estimates from 20,000 MCMC samples; the window is computed for each sample as the age of crown Dicondylia minus that of crown Pterygota and cannot be negative, so its density is estimated with a kernel reflected at zero. Values for all analyses are given in Supplementary Table 8.

**Extended Data Fig. 3.**
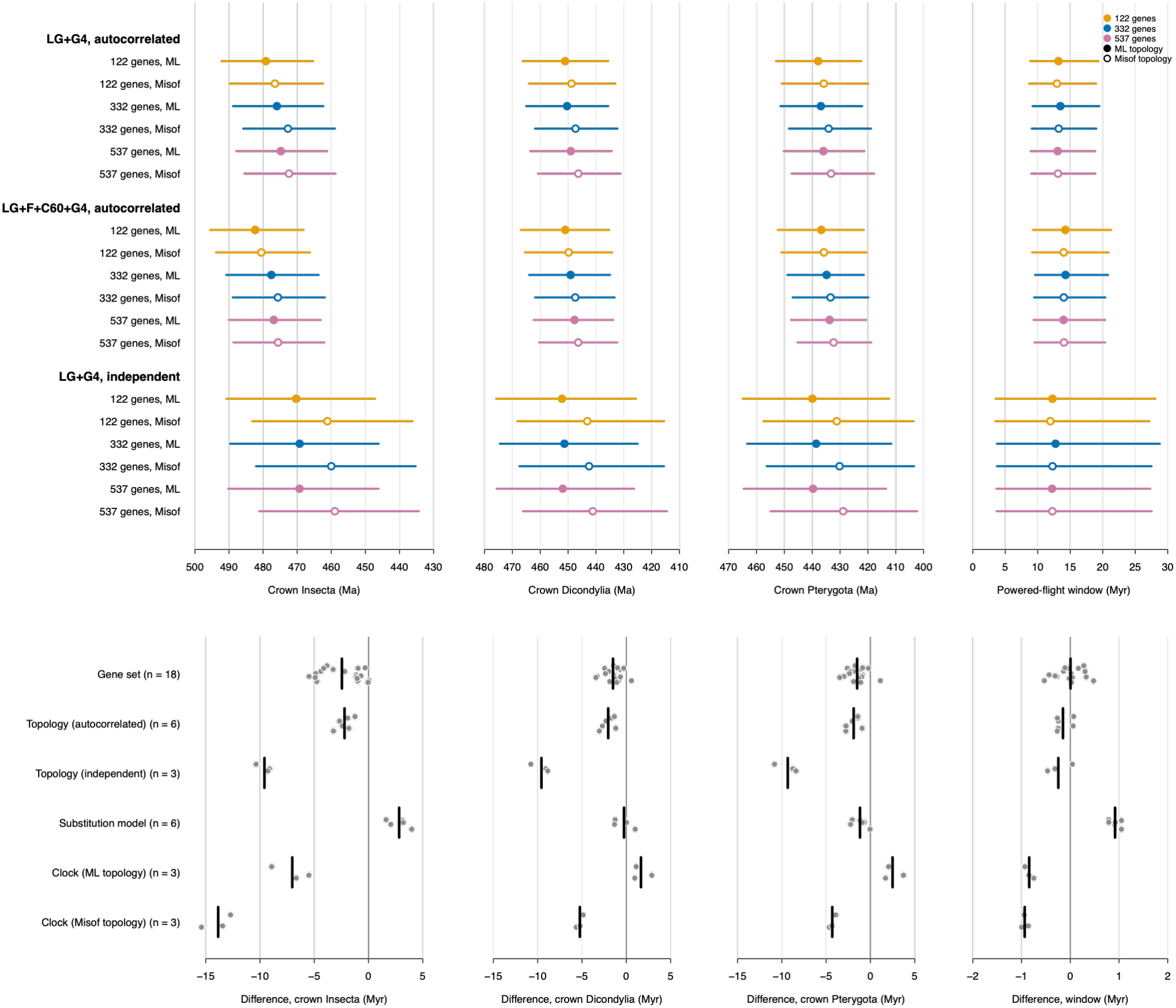
Sensitivity of divergence times to gene set, topology, substitution model and clock model. a, Posterior means (circles) and 95% credible intervals (lines) of the ages of crown Insecta, crown Dicondylia and crown Pterygota and of the length of the wing-acquisition window in 18 unpartitioned analyses with soft fossil minimum ages and a hard root maximum. Colours indicate gene sets; filled circles, ML topology of each gene set; open circles, topology of Misof et al. (2014). LG+F+C60+G4 was used only with the autocorrelated-rates clock. b, Differences in posterior mean ages and in the mean length of the window between matched analyses that differ in one setting: larger minus smaller gene set; Misof minus ML topology under each clock model; LG+F+C60+G4 minus LG+G4 (autocorrelated rates only); and independent minus autocorrelated rates on each topology. Grey points, individual matched pairs; black bars, mean differences. The three age panels share the same scale. Values are given in Supplementary Table 5 (posterior ages in the “Ages” sheet and matched differences in the “Matched comparisons” sheet).

**Extended Data Fig. 4.**
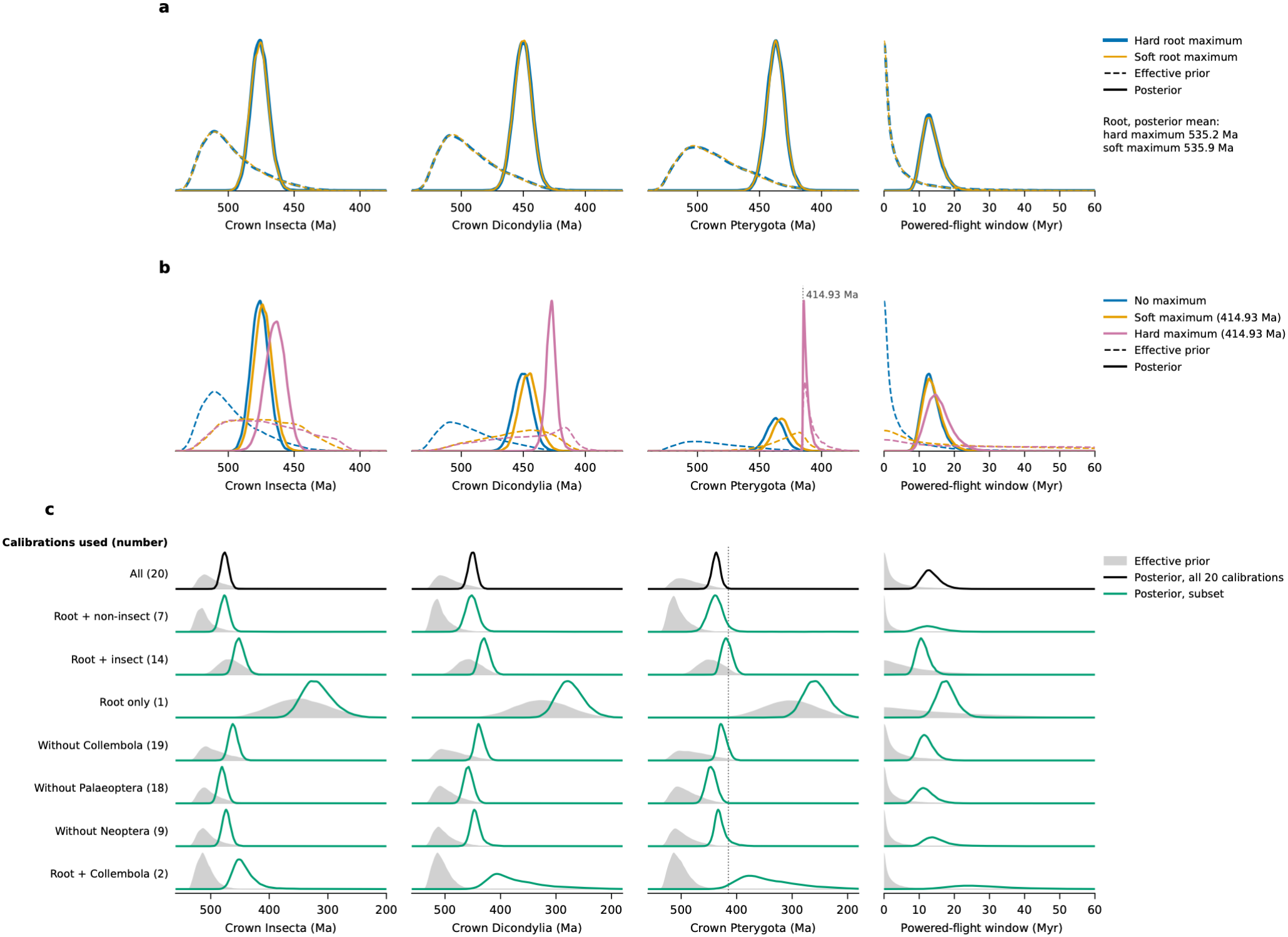
Effect of fossil calibration settings on the ages of crown Insecta, Dicondylia and Pterygota and on the wing-acquisition window. All analyses use 332 genes on the maximum-likelihood topology, LG+G4, autocorrelated rates, no partitioning and soft fossil minima. Effective priors (MCMCtree run without sequence data) are shown as dashed lines in a and b and as grey areas in c; posteriors are solid lines. Densities are kernel density estimates from 20,000 MCMC samples. The window is computed for each sample as the age of crown Dicondylia minus that of crown Pterygota; it cannot be negative, so its effective prior is highest at zero. a, Hard (pU = 0) versus soft (pU = 0.025) maximum on the root (539.4 Ma); posterior mean root ages are 535.2 and 535.9 Ma. b, No maximum, a soft maximum or a hard maximum of 414.93 Ma (dotted line) on crown Pterygota. c, Calibration ablation. Each row shows the calibrations retained (number in parentheses; numbering as in Supplementary Note 1) and is scaled to its own maximum. All, nos 1–20; root + non-insect, nos 1–7 (root, five crustacean calibrations and Collembola); root + insect, nos 1 and 8–20; root only, no. 1; without Collembola, no. 7 removed; without Palaeoptera, nos 8 and 9 removed; without Neoptera, nos 10–20 removed; root + Collembola, nos 1 and 7. Posterior means and 95% credible intervals are given in Supplementary Table 6.

**Extended Data Fig. 5.**
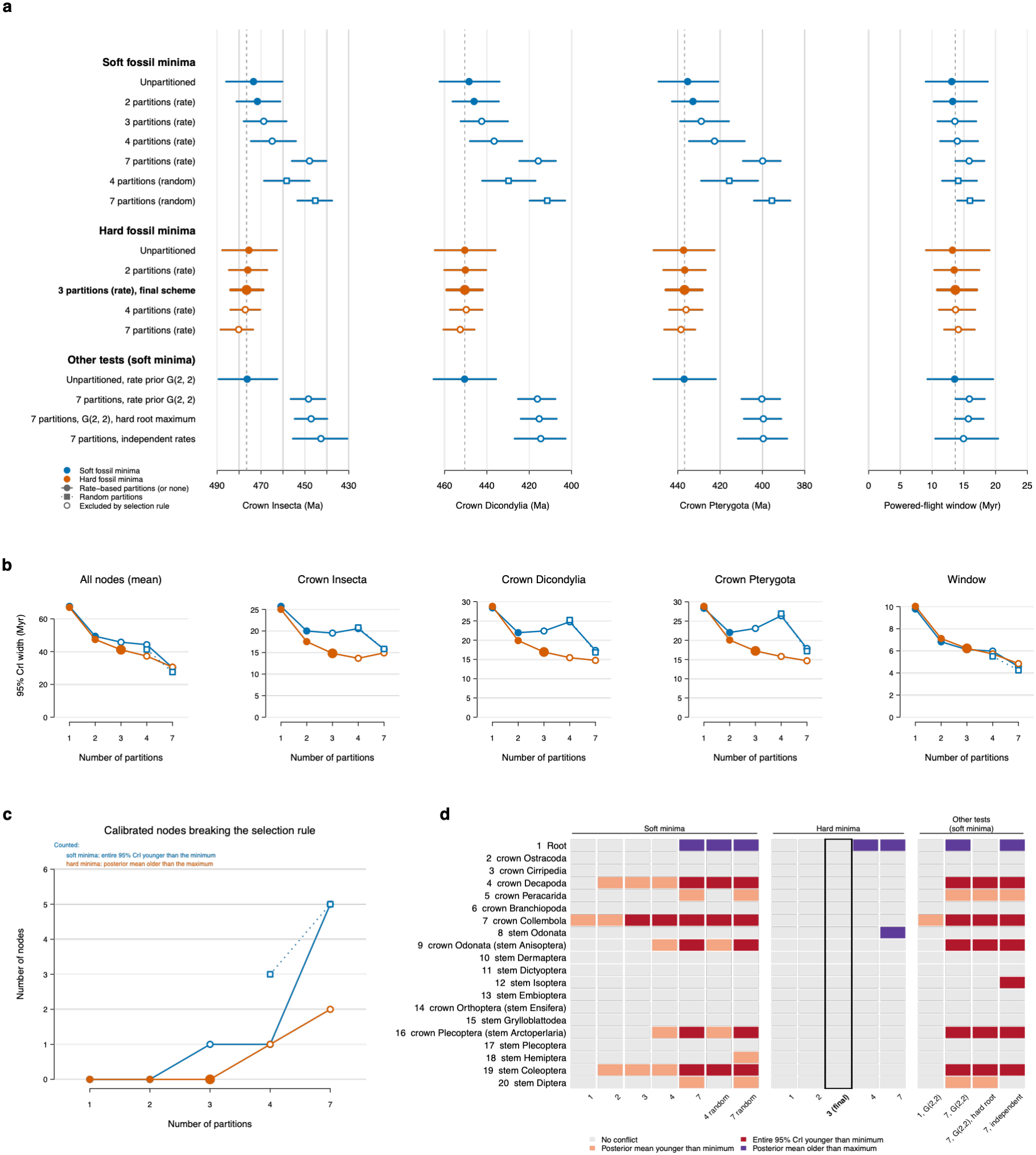
Effects of partitioning scheme and fossil minimum bounds on divergence times (Stage III). All analyses use 332 genes on the maximum-likelihood topology, LG+G4, a soft root maximum and no maximum on crown Pterygota; unless stated otherwise, rate priors are data-informed and rates are autocorrelated. a, Posterior means and 95% credible intervals for crown Insecta, crown Dicondylia, crown Pterygota and the wing-acquisition window in 16 analyses: rate-based or random partitioning under soft fossil minima, rate-based partitioning under hard fossil minima, and further tests of the rate prior (G(2, 2)), a hard root maximum and the independent-rates clock. Large symbols, bold label and dashed lines, main analysis (three rate-based partitions, hard fossil minima). b, Width of the 95% credible interval against the number of partitions, averaged over all nodes (left) and for each of the four quantities in a. c, Number of calibrated nodes that break the selection rule: under soft minima, nodes whose entire 95% credible interval is younger than the fossil minimum; under hard minima, nodes whose posterior mean is older than the maximum. d, Status of each of the 20 calibrated nodes (rows; numbered as in Supplementary Note 1) in each analysis (columns; grouped and ordered as in a, with the main analysis outlined): no conflict; posterior mean younger than the fossil minimum; entire 95% credible interval younger than the minimum; posterior mean older than the maximum. In a–c: blue, soft fossil minima; orange, hard fossil minima; circles and solid lines, rate-based partitions or unpartitioned data; squares and dotted lines, random partitions (four and seven partitions only); open symbols, analyses excluded by the selection rule. Values are given in Supplementary Table 7.

**Extended Data Fig. 6.**
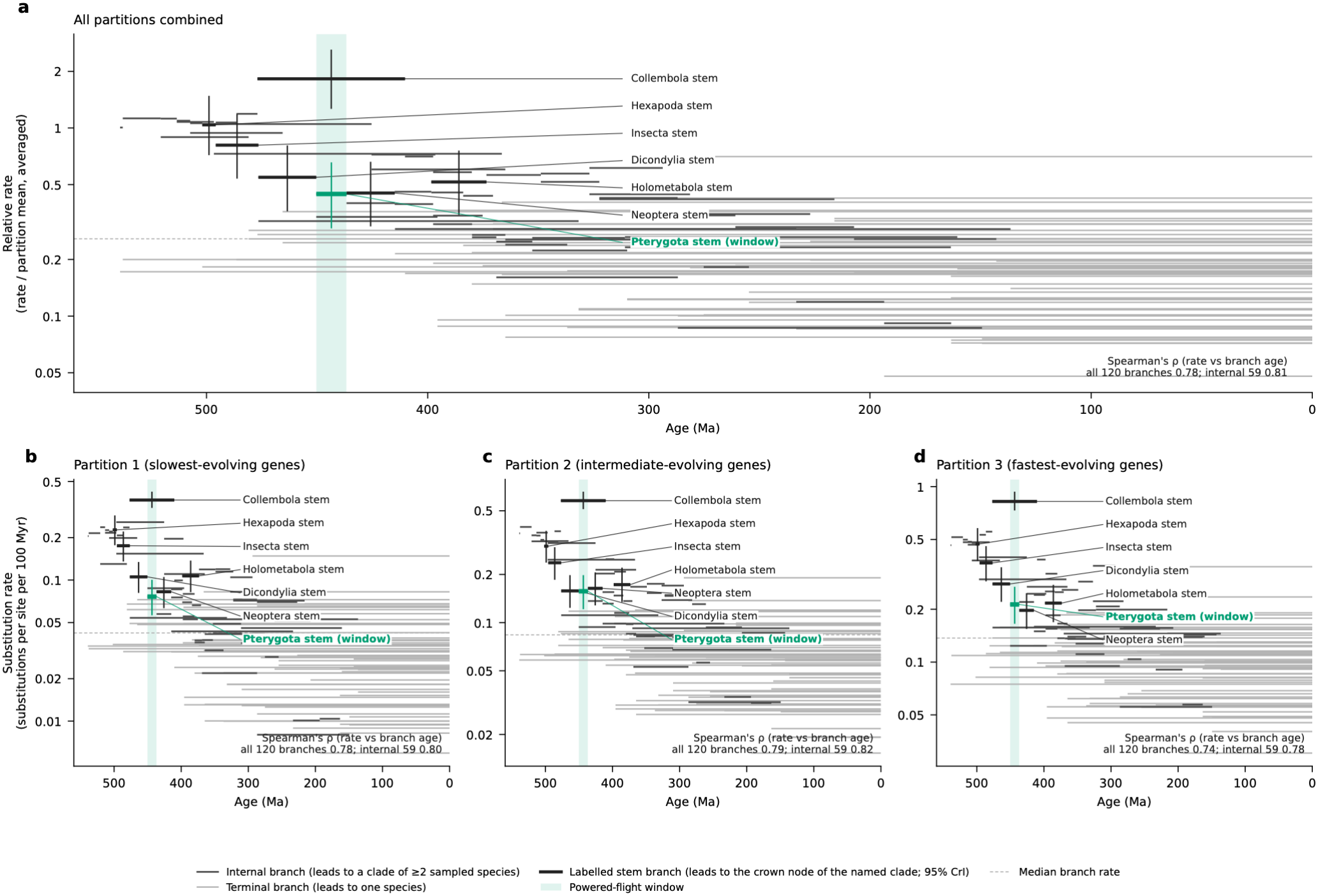
Branch-specific substitution rates through time in the final dating analysis. a, Rates averaged across the three partitions (each branch rate divided by its partition mean within each posterior sample, then averaged; Methods). b–d, Rates in each partition, ordered by median branch rate from slowest- (b) to fastest-evolving genes (d). Each branch is drawn as a horizontal segment spanning its posterior mean start and end ages, at its posterior mean rate (log scale); internal branches are dark grey and terminal branches light grey. Labelled stem branches (the branch leading to the crown node of the named clade) are shown in black with their 95% credible intervals. The pterygote stem branch, which spans the wing-acquisition window (green shading), is shown in green. The stem branch of Collembola, the fastest internal branch in all partitions, is shown for comparison. Dashed lines mark the median branch rate. Spearman’s ρ between posterior mean rate and branch midpoint age is given for all branches and for internal branches, as a description only (Methods). Rates are from 20,000 posterior samples of the main analysis rerun with print = 2. Values for all branches are given in Supplementary Table 10.

**Extended Data Fig. 7.**
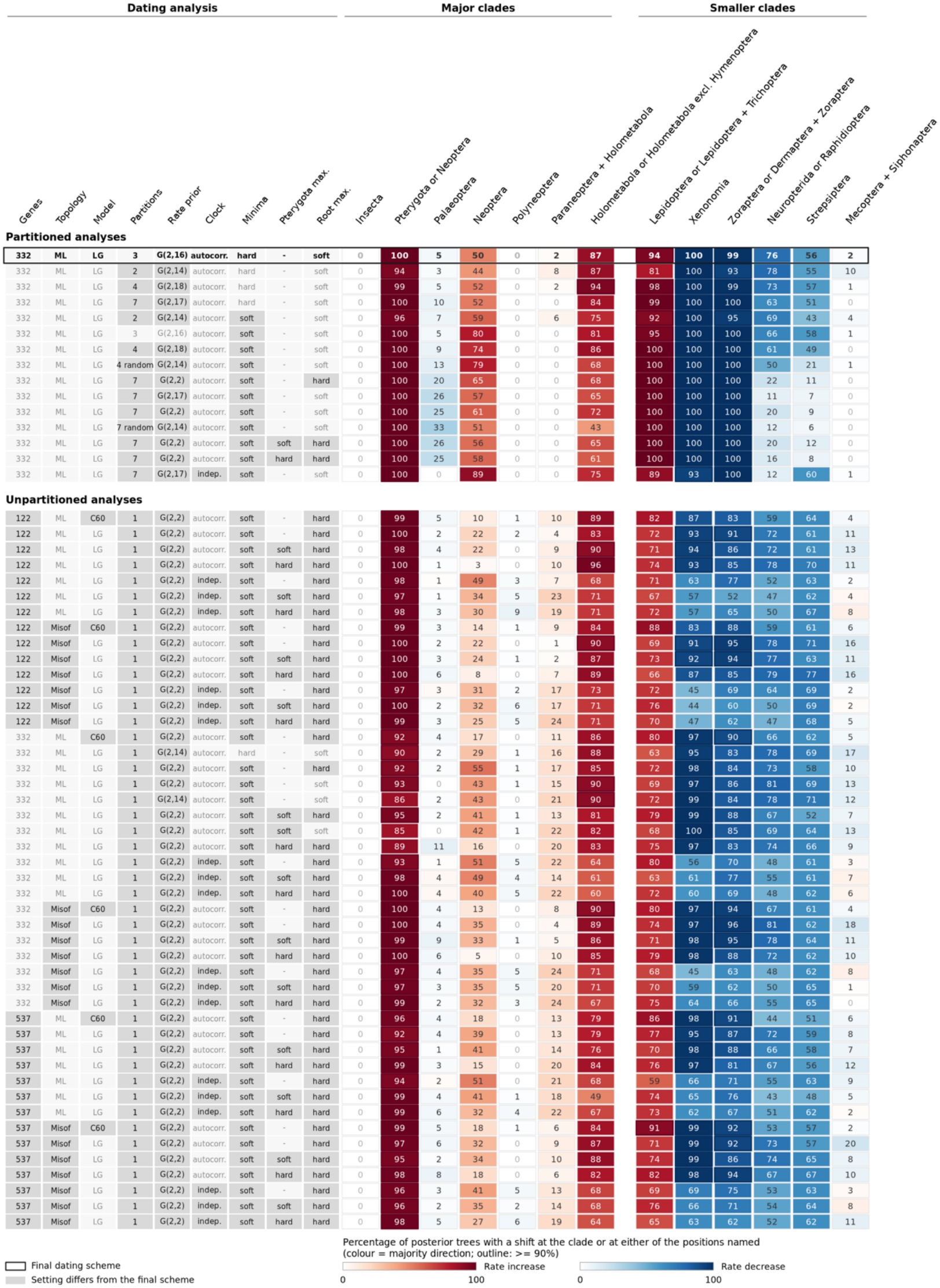
Sensitivity of inferred diversification-rate shifts to divergence-time estimation. MEDUSA (Yule model) was applied to 100 posterior time trees from each of 61 dating analyses (rows; 15 partitioned and 46 unpartitioned). Left, settings of each dating analysis (Methods; Extended Data Figs. 3-5); settings that differ from the main analysis (outlined, bold) are shaded. Right, percentage of the 100 posterior trees in which a rate shift was recovered for each clade, counting shifts in either direction. Columns labelled “A or B” combine alternative positions of a single shift on adjacent nodes that were never recovered in the same tree (Fig. 3a; Methods), and give the percentage of trees with the shift at either position. Colours indicate the direction of the shift in the majority of trees (red, increase; blue, decrease); colour intensity is proportional to the percentage; cells with at least 90% are outlined. Values are given in Supplementary Table 11.

