## Supplementary Information for "An ancient origin and a short evolutionary window for insect flight"

*Corresponding authors: yingying.cui@bristol.ac.uk; Davide.Pisani@bristol.ac.uk

### Supplementary Results

#### *1.Phylogenomic relationships and topology tests*

Phylogenetic analyses of the three datasets under the two substitution models yielded broadly congruent topologies (Extended Data Fig. 1a), with pairwise unrooted Robinson–Foulds (RF) distances ranging from 4 to 8, corresponding to 54–56 shared bipartitions out of 58 (Extended Data Fig. 1b). Within each dataset, the topologies inferred under LG+G4 and LG+F+C60+G4 differed by an RF distance of 4. Under LG+F+C60+G4, the topologies inferred from the 332- and 537-gene datasets were more similar to each other (RF = 4) than to that inferred from the 122-gene dataset (RF = 8 in both comparisons). Among the six ML topologies, that inferred from the 332-gene dataset under LG+F+C60+G4 exhibited the greatest topological congruence with the alternative topology adapted from Misof et al. (2014)[1], sharing 55 of the 58 bipartitions (RF = 6).

Across the six ML topologies inferred from the three datasets under two substitution models, 51 of the 58 bipartitions (87.9%) were consistently recovered. Including the alternative topology adapted from Misof et al. (2014)[1], 50 bipartitions were shared across all seven topologies (Supplementary Table 3).

The 332-gene C60 topology differed from the Misof topology in three bipartitions, reflecting alternative relationships among non-insect hexapods, within Paraneoptera and within Polyneoptera (Extended Data Fig. 1a, d). A bipartition grouping Protura, Diplura and Collembola was consistently recovered across all six ML analyses, in contrast to the grouping of Diplura with Insecta in the Misof topology. The monophyly of Paraneoptera was recovered in five of the six ML analyses, whereas the 122-gene C60 analysis grouped Psocodea with Holometabola, consistent with the Misof topology. Plecoptera and Orthoptera were recovered as sister groups in the 332- and 537-gene analyses under both substitution models, but not in either of the 122-gene analyses or the Misof topology (Extended Data Fig. 1d; Supplementary Table 3).

Approximately unbiased (AU) tests under the LG+F+C60+G4 model did not reject the topology of the main analysis (the 332-gene LG+F+C60+G4 tree) with either the 332-gene dataset, for which it had the highest likelihood ($p = 0.57$), or the largest, 537-gene dataset ($p = 0.49$), whereas it was rejected with the smallest, 122-gene dataset ($p = 0.017$). The topology of Misof et al. (2014) was rejected by all three datasets ($p < 0.001$) (Extended Data Fig. 1c; Supplementary Table 4). The alternative topologies differed from the main-analysis topology in the placement of Dictyoptera within Polyneoptera, the relationships among entognathan lineages, the monophyly of Paraneoptera and, among crustaceans, the relationships among Ostracoda, Communostraca and Allotriocarida, the position of Branchiopoda and relationships within Malacostraca. None of these differences affected the nodes that define the wing-acquisition window: crown Dicondylia and crown Pterygota were identical in all candidate trees (Supplementary Tables 3,4). Among crustaceans, the main-analysis topology agrees with a recent phylogenomic analysis[2] with dense crustacean sampling in the early divergence of Oligostraca, the placement of Branchiopoda within Allotriocarida and the monophyly of Peracarida, relationships that were stable across substitution models and inference methods in that study, whereas the alternative topologies departed from it at these nodes.

#### *2.Sensitivity of divergence times to molecular data and evolutionary models*

Across 18 unpartitioned analyses (soft fossil minimum bounds, a hard root maximum and no maximum on crown Pterygota), posterior mean ages of crown Pterygota ranged from 428.9 to 439.9 Ma (crown Hexapoda, 486.1–498.9 Ma; Insecta, 459.0–482.3 Ma; Dicondylia, 441.1–

452.2 Ma (Extended Data Fig. 3a; Supplementary Table 5). In matched comparisons, changing the gene set or the substitution model resulted in mean absolute differences in node ages of 0.6–2.8 Myr (maxima for crown Pterygota of 3.5 and 2.2 Myr, respectively) and did not consistently narrow the credible intervals (Extended Data Fig. 3b; Supplementary Table 5). Crown Insecta, Dicondylia and Pterygota were younger on the Misof topology than on the ML topologies, by about 2 Myr under the autocorrelated-rates clock but by about 9–10 Myr under the independent-rates clock. The clock model had the largest effect on deep nodes: under independent rates, crown Insecta was 5.5–15.4 Myr younger and crown Hexapoda 5.7–9.7 Myr younger, whereas crown Pterygota changed by only 1.7–4.7 Myr, although its 95% credible intervals were 1.7–1.8 times as wide (Extended Data Fig. 3).

The wing-acquisition window was the most stable quantity. Its posterior means ranged from 11.9 to 14.3 Myr, and no single factor changed them by more than 1.1 Myr; only its precision depended strongly on the clock model (credible-interval widths of 9.9–12.0 Myr under autocorrelated rates versus 23.7–25.1 Myr under independent rates; Extended Data Fig. 3; Supplementary Table 5).

Bayesian model comparisons of relaxed clocks have generally favoured autocorrelated over independent rates for empirical protein and genomic data sets[3,4]. We therefore used the autocorrelated-rates clock in subsequent analyses and retained the independent-rates clock for sensitivity analyses. Importantly, the age of crown Pterygota and the mean length of the wing-acquisition window were consistent between the two clock models, whereas the ages of deeper nodes were not.

##### *3.Sensitivity of divergence times to fossil calibrations*

The effective prior placed crown Pterygota at 479–488 Ma (means), whereas the posterior means were 433–438 Ma, showing that the molecular data pulled its age substantially younger than the effective prior (Extended Data Figs. 2, 4b; Supplementary Tables 6, 8). A maximum age for crown Pterygota derived from the earliest hexapod fossils (414.93 Ma) nevertheless had a marked effect. Under the autocorrelated-rates clock, a soft maximum made crown Pterygota 4.6–5.4 Myr younger (posterior means 428.5–432.6 Ma), but in all six matched comparisons the posterior probability that it predates 414.93 Ma (0.96–0.99) exceeded that under the corresponding effective prior (0.69–0.82), indicating that the molecular data favoured ages older than this fossil-based maximum under the calibration scheme examined (Extended Data Fig. 4b; Supplementary Table 6). Under the independent-rates clock, the soft maximum had a larger effect (9.6–13.2 Myr younger), and the posterior probability of an age older than 414.93 Ma differed little from the effective prior (changes of −0.04 to +0.04). A hard maximum truncated the posterior at the bound (means 411.5–412.0 Ma; upper 95% limits 414.8–414.9 Ma) and propagated to deeper nodes, making crown Dicondylia 20.0–24.1 Myr and crown Insecta 11.0–11.8 Myr younger (Extended Data Fig. 4b). Treating the root maximum as soft rather than hard made the root only 0.7–0.8 Myr older and changed the other key nodes by $\leq$ 0.7 Myr (Extended Data Fig. 4a; Supplementary Table 6); the effects of hard fossil minimum bounds are described with the partitioning analyses below.

Molecular data substantially constrained the length of the wing-acquisition window despite large differences in its effective prior (Extended Data Figs. 2, 4b). Without a maximum on crown Pterygota, the effective priors on the window had means of 5–7 Myr (95% credible intervals spanning 0–42 Myr), whereas the posterior means were 12.9–13.7 Myr (spanning 8.7–19.5 Myr). Under the hard maximum, the effective priors had means of 35–42 Myr (spanning 0.4–105 Myr), but the posterior means were only 14.8–15.6 Myr, 1.7–2.2 Myr longer than without a maximum. The soft maximum lengthened the window by 0.4–0.5 Myr. Under the independent-rates clock with a hard maximum, the window lengthened by up to 5.7 Myr (posterior means 15.3–18.5 Myr) (Supplementary Table 6).

Calibrations beyond the root were critical for constraining the timescale of early insect evolution (Extended Data Fig. 4c; Supplementary Table 6). With the root calibration alone, crown Pterygota was dated to 256.3 Ma (95% CrI 208.2–298.1 Ma), more than 150 Myr younger than the earliest hexapod fossils. With the root and non-insect calibrations only (five crustacean calibrations and Collembola), it was dated to 434.7 Ma, close to the baseline with all 20 calibrations (436.9 Ma), whereas with the root and insect calibrations only it was 19.5 Myr younger (417.4 Ma). Among the targeted calibration-removal experiments, excluding the Collembola and Palaeoptera calibrations had the largest and opposite effects, making crown Pterygota 11.6 Myr younger and 8.6 Myr older, respectively. Across the tested schemes that retained at least seven calibrations, the window remained between 11.0 and 15.4 Myr.

##### *4.Effects of partitioning on estimation precision and fossil calibration consistency*

Partitioning the alignment improved precision but, with fossil minimum ages as soft bounds, yielded divergence time estimates increasingly inconsistent with the fossil record (Extended Data Fig. 5a–d; Supplementary Table 7). Relative to the unpartitioned analysis, the mean width of the 95% credible intervals across all internal nodes decreased by 27% with two partitions and by 55% with seven partitions (Extended Data Fig. 5b). For the key nodes, however, precision did not improve steadily with the number of partitions: under soft minima, the 95% credible interval of crown Pterygota spanned 28.3 Myr without partitioning, 22.1 Myr with two, 23.1 Myr with three and 26.4 Myr with four partitions, and narrowed further only with seven (17.8 Myr). At the same time, ages became younger: crown Pterygota was dated to 435.3 Ma without partitioning, 432.8 Ma with two partitions and 399.9 Ma with seven partitions (Extended Data Fig. 5a). The number of calibrated nodes whose posterior mean was younger than the fossil minimum increased from one without partitioning to three with two partitions and seven with seven partitions, and from three rate-based partitions onwards the entire 95% credible interval of at least one node fell below its minimum (Extended Data Fig. 5c, d). These discrepancies were concentrated in a few calibrations including crown Collembola, crown Decapoda and stem Coleoptera, and spread to crown Odonata, crown Plecoptera and crown Peracarida as the number of partitions increased (Extended Data Fig. 5d; Supplementary Table 7). Random allocation of genes to four or seven partitions produced younger ages for crown Pterygota (415.7 and 395.5 Ma, respectively) and as many or more discrepancies with fossil calibrations as rate-based allocation, indicating that these effects were not specific to rate-based grouping (Extended Data Fig. 5a, c). Under seven partitions, the prior on the mean substitution rate, the root maximum and the clock model had little effect on the age of crown Pterygota (0.4, 0.7 and 0.3 Myr, respectively), although the independent-rates clock placed the termite calibration far below its minimum (posterior mean 66.4 Ma versus 125.77 Ma; Extended Data Fig. 5d).

Treating fossil minimum ages as hard bounds prevented posterior ages from falling below fossil minima and substantially reduced differences in age estimates among partitioning schemes (Extended Data Fig. 5a, c). With hard minima, crown Pterygota was dated to 437.2 Ma without partitioning, 436.7 Ma with two partitions, 436.8 Ma with three, 436.1 Ma with four and 438.5 Ma with seven partitions, and the mean length of the wing-acquisition window to 13.2, 13.5, 13.7, 13.7 and 14.1 Myr, respectively. With more partitions, however, the tension was displaced to nodes bounded by maxima. With four partitions, the posterior mean age of the root (539.7 Ma) exceeded its soft maximum (539.4 Ma). With seven partitions, the posterior mean ages of the root (544.8 Ma) and crown Palaeoptera (416.2 Ma) exceeded their soft maxima (539.4 and

414.93 Ma) (Extended Data Fig. 5c, d). With two and three partitions and hard minima, no posterior mean age fell outside the specified fossil calibration bounds, and the mean credible interval width was 29% and 39% smaller, respectively, than in the unpartitioned analysis with hard minima (Extended Data Fig. 5b). The three-partition scheme, the most precise scheme consistent with all calibrations, was therefore adopted for subsequent dating analyses (Methods). Across all 16 analyses in this stage, posterior mean ages of crown Pterygota varied by 43.0 Myr (395.5–438.5 Ma), whereas the mean length of the wing-acquisition window remained between 13.1 and 16.0 Myr (Supplementary Table 7).

#### *5.Molecular evolutionary rates along the pterygote stem lineage*

Branch-specific substitution rates estimated under the autocorrelated-rates clock declined from the deepest to the most recent branches (Extended Data Fig. 6). Averaged across the three partitions, posterior mean rates were strongly correlated with branch midpoint age (Spearman's $\rho = 0.78$ across 120 branches and 0.81 across the 59 internal branches; Extended Data Fig. 6a), and the same pattern held in each partition separately ($\rho$ = 0.74–0.79 and 0.78–0.82, respectively; (Extended Data Fig. 6b-d). The pterygote stem branch, which spans the wing-acquisition window, evolved at 1.73 times the median branch rate (percentile among branches, 75; 95% CrI 67–82). This was slower than the stem branches of Hexapoda (4.03 times), Insecta (3.15 times) and Dicondylia (2.12 times), and similar to those of Neoptera (1.75 times) and Holometabola (2.00 times), a pattern consistent across partitions (1.56–1.87 times the median). In partitions 1–3, the pterygote stem branch evolved at 1.81, 1.87 and 1.56 times the median branch rate (percentiles 73, 78 and 74), compared with 5.38, 3.58 and 3.44 times for the stem of Hexapoda, 4.15, 2.82 and 2.68 times for Insecta, 2.50, 1.88 and 2.04 times for Dicondylia, 1.96, 1.95 and 1.44 times for Neoptera and 2.54, 2.06 and 1.58 times for Holometabola. In partition 2, the rate of the pterygote stem branch was thus similar to that of the dicondylian stem branch. Rates of all branches are provided as Supplementary Table 10. Thus, wing acquisition was not associated with an exceptional acceleration of molecular evolution relative to this overall trend.

#### *6.Diversification dynamics in early insect evolution*

To ask whether the acquisition of wings was followed by a change in diversification, we estimated shifts in net diversification rate with MEDUSA[5] on 100 posterior time trees, with one terminal per order and its described species richness (Fig. 3a). Against a background rate of 0.017 lineages per lineage per Myr, every tree recovered an increase at the origin of winged insects. It was placed either at crown Pterygota (50% of trees; rate ratio 1.65, 2.5–97.5% quantiles 1.50–1.78) or at crown Neoptera (50%; 1.56, 1.49–1.68), never at both. Because the two nodes are adjacent and the placements are mutually exclusive, we treat them as alternative positions of a single shift. Two further increases were nested within this regime. One was in Holometabola (87% of trees in total: 70% at the crown node, 1.46, 1.33–1.60; 17% at Holometabola excluding Hymenoptera, 1.40, 1.28–1.49). The other was in Lepidoptera (94%: 51% on the Lepidoptera branch, 1.35, 1.27–1.42; 43% on Lepidoptera + Trichoptera, 1.45, 1.35–2.13). Coleoptera did not require a shift of its own (17% of trees): its richness is accommodated by the elevated rate it shares with other holometabolans. All rate decreases were in species-poor lineages: Xenonomia (100%; 0.40, 0.36–0.45), Zoraptera (99%; 0.37, 0.35–0.41), Neuropterida (76%; 0.72, 0.68–0.76) and Strepsiptera (56%; 0.54, 0.52–0.56) (Supplementary Table 11).

Allowing birth–death regimes (a mixed Yule and birth–death model) did not change this picture except at the origin of wings. Of 787 regimes across the 100 trees, 93 were fitted as birth–death, all with relative extinction close to one ($\varepsilon$ = 0.966–1.000, median 0.999), indicating that the extra parameter mainly absorbed rate variation rather than identifying extinction. Under this model, the increase at crown Pterygota was recovered in only 1% of trees, whereas an increase at Paraneoptera + Holometabola was recovered in all trees (Supplementary Table 11). We therefore report the Yule results in the main text (Methods).

These inferences were largely robust to divergence-time estimation (Extended Data Fig. 7). Across 61 dating analyses, the increase at Pterygota or Neoptera was recovered in 85–100% of trees in every analysis (median 99%). Its position varied with the dating scheme: partitioned analyses mostly placed it at Neoptera, and analyses with the C60 model or a hard maximum on crown Pterygota mostly at Pterygota. The increases in Holometabola and Lepidoptera were recovered in at least half of the trees in 59 and 61 analyses, respectively, and the decreases in Zoraptera and Xenonomia in 61 and 57. The decreases in Neuropterida and Strepsiptera were weaker under some schemes, particularly with seven partitions (recovered in $\geqslant 50\%$ of trees in 47 and 51 analyses). No analysis supported a shift at Insecta, Palaeoptera, Polyneoptera, Paraneoptera + Holometabola or Mecoptera + Siphonaptera in more than a third of trees.

Comparisons of species richness with expectation[6], which do not depend on locating shifts, gave a consistent picture (Fig. 3b,c; Supplementary Table 12). Under the MEDUSA background rate, crown Pterygota, Neoptera and Holometabola were richer than expected for their ages in all trees. Under the rate of crown Hexapoda, they were richer than expected both without extinction ($\varepsilon = 0$; all trees) and with high extinction ($\varepsilon = 0.9$; 81–100% of trees). Crown Insecta was within the expected range, and Palaeoptera was poorer than expected without extinction (98% of trees). Among orders, Coleoptera, Diptera, Lepidoptera and Trichoptera exceeded the expected range under both values of $\varepsilon$. Grylloblattodea, Mantophasmatodea, Zoraptera and the apterygote orders except Collembola fell below it under both values of $\varepsilon$, and Collembola under $\varepsilon = 0.9$ only. Sister-group comparisons[7] gave the same result: Pterygota is richer than Zygentoma ($P = 0.00075$), Dicondylia than Archaeognatha ($P = 0.0011$), and Neoptera than Palaeoptera ($P = 0.020$). Hexapod diversification therefore increased once, at or shortly after the origin of wings, and was later amplified within Holometabola. Our data cannot distinguish whether this increase is associated with flight itself or with wing folding in Neoptera.

### Supplementary Note 1.

*Fossil calibrations.*

| | **Fossil** | **Clade-classification** | **Minimum Age (Ma)** | **Maximum age (Ma)** |
|---|---|---|---|---|
| 1 | *Yicaris dianensis* | Root | 514 | 539.4 |
| 2 | *Luprisca incuba* | crown-Myodocopa (crown-Ostracoda) | 444.3 | 509 |
| 3 | *Illilepas damrowi* | crown-Cirripedia | 306.9 | 521 |
| 4 | *Palaeopalaemon newberryi* | crown-Reptantia (crown-Decapoda) | 358.67 | 521 |
| 5 | *Oxyuropoda ligioides* | crown-Peracarida | 358.2 | 521 |
| 6 | *Lepidocaris rhyniensis* | crown-Branchiopoda | 408.67 | 521 |
| 7 | *Rhyniella praecursor* | crown-Collembola | 408.67 | 521 |
| 8 | *Tupacsala niunamenos* | stem-Odonata | 324 | 414.93 |
| 9 | *Heterophlebia buckmani* | crown Odonata (stem Anisoptera) | 179.66 | 414.93 |
| 10 | *Protelytron permianum* | stem Dermaptera | 274 | 414.93 |
| 11 | *Qilianiblatta namurensis* | stem Dictyoptera | 306.9 | 414.93 |
| 12 | *Valditermes brenanae* | stem Isoptera | 125.77 | 414.93 |
| 13 | *Alexarasnia rossica* | stem Embioptera | 254.1 | 414.93 |
| 14 | *Raphogla rubra* | crown Orthoptera (Stem Ensifera) | 274 | 414.93 |
| 15 | *Plesioblattogryllus magnificus* | stem Grylloblattodea | 158.1 | 414.93 |
| 16 | *Palaeotaeniopteryx elegans* | crown Plecoptera (stem Arctoperlaria) | 266.5 | 414.93 |
| 17 | *Gulou carpenteri* | stem Plecoptera | 306.9 | 414.93 |
| 18 | *Protoprosbole straeleni* | stem Hemiptera | 319.9 | 414.93 |
| 19 | *Coleopsis archaica* | stem Coleoptera | 289.84 | 414.93 |
| 20 | *Grauvogelia arzvilleriana* | stem Diptera | 241.184 | 414.93 |

*Fossil calibration justifications.*

#### Root

*Yicaris dianensis* Zhang et al., 2007[8]

**Justification**. The selection of this species follows Bernot et al. (2023)[2]. The minimum age constraint follows Wolfe et al. (2016)[9]. The soft maximum age constraint is based on the earliest occurrences of *Rusophycus*, which have been documented from the earliest Fortunian (earliest Cambrian; Daley et al., 2018)[10]. Accordingly, the maximum age is set at 539.4 Ma, corresponding to the older bound of the estimated age of the base of the Cambrian (538.8 ± 0.6 Ma; Peng et al., 2020)[11].

#### Crown-Ostracoda

*Luprisca incuba* Siveter et al., 2014[12]

**Justification**. The selection of this species follows Bernot et al. (2023)[2]. The age constraint follows Wolfe et al. (2016)[9], except that the minimum age has been updated based on the upper boundary of the Katian, dated to 445.2 Ma ± 0.9 Myr according to the updated International Chronostratigraphic Chart (v2026/06)[13], providing a minimum age of 444.3 Ma.

#### Crown-Cirripedia

*Illilepas damrowi* Schram, 1986[14]

**Justification**. The selection of this species follows Bernot et al. (2023)[2]. The age constraint follows Wolfe et al. (2016)[9].

#### Crown-Decapoda

*Palaeopalaemon newberryi* Whitfield, 1880[15]

**Justification**. The selection of this species follows Bernot et al. (2023)[2]. The age constraint follows Wolfe et al. (2016)[9], except that the minimum age has been updated based on the upper boundary of the Famennian, dated to 358.86 Ma ± 0.19 Myr according to the updated International Chronostratigraphic Chart (v2026/06)[13], providing a minimum age of 358.67 Ma.

#### Crown-Peracarida

*Oxyuropoda ligioides* Carpenter & Swain 1908[16]

**Justification**. The selection of this species and the age constraint follow Bernot et al. (2023)[2].

#### Crown-Branchiopoda

*Lepidocaris rhyniensis* Scourfield, 1926[17]

**Justification**. The selection of this species follows Bernot et al. (2023)[2]. The age constraint follows Wolfe et al. (2016)[9], except that the minimum age has been updated based on the Pragian-Emsian boundary, dated to 410.62 Ma ± 1.95 Myr according to the updated International Chronostratigraphic Chart (v2026/06)[13], providing a minimum age of 408.67 Ma.

#### Crown-Collembola

*Rhyniella praecursor* Hirst and Maulik, 1926[18]

**Justification**. The selection of this species follows Bernot et al. (2023)[2]. The age constraints are as specified for Node 6.

#### Stem-Odonata

*Tupacsala niunamenos* Petrulevičius and Gutiérrez, 2016[19]

**Justification**. This species is universally considered the oldest known stem-Odonata. The minimum age constraint follows Petrulevičius and Gutiérrez, 2016[19]. The maximum age constraint follows Wolfe et al. (2016)[9], which is estimated from the oldest hexapod *R. praecursor*, from the Rhynie Chert. Therefore, the constraint is defined at 414.93 Ma (413.02 ± 1.91) for the base of the Pragian Stage.

#### Crown-Odonata / stem-Anisoptera

*Heterophlebia buckmani* (Brodie, 1849)[20]

**Justification**. The phylogenetic placement of this species as a crown-Odonata / stem-Anisoptera is supported by morphological phylogenetic analyses of Rehn (2003)[21] and Fleck et al. (2003)[22] and has never been questioned. The minimum age constraint follows Wolfe et al. (2016)[9]. The maximum age is as specified for Node 8.

#### Stem-Dermaptera

*Protelytron permianum* Tillyard, 1913

**Justification**. The phylogenetic justification of this species as a stem-Dermaptera was provided by Evangelista et al. (2019)[23]. The minimum age constraint follows Wolfe et al. (2016)[9], but has been updated based on the upper boundary of the Kungurian, dated to 274.4 Ma ± 0.4 Myr according to the updated International Chronostratigraphic Chart (v2026/06)[13], providing a minimum age of 274 Ma. The maximum age is as specified for Node 8.

**Note.** The recently described *Carbolytron oudardi* Peng, Roques, Nel & Boderau (2026)[24] was considered as the oldest known Carboniferous Protelytroptera (hence stem-Dermaptera). However, uncertainty regarding its systematic placement, particularly the interpretation of wing/wing venation features due to the condition of the fossil preservation, raises concerns about its suitability as a calibration. We therefore exclude this species and retain *P. permianum* as the calibration for stem-Dermaptera.

#### Stem-Dictyoptera

*Qilianiblatta namurensis* Zhang, Schneider & Hong, 2013[25]

**Justification**. The phylogenetic justification of this species as a stem-Dictyoptera was provided by Evangelista et al. (2019)[23]. This species is from Xiaheyan Locality, with the age of fossiliferous layers reassessed by Trümper et al. (2019)[26]. The minimum age constraint was defined at 306.9 Ma (307.0 ± 0.1) based on the end of the Moscovian Stage. The maximum age is as specified for Node 8.

#### Stem-Isoptera

*Valditermes brenanae* Jarzembowski, 1981[27]

**Justification**. The phylogenetic justification of this species as a stem-Isoptera was provided by Evangelista et al. (2019)[23]. The minimum age constraint follows Wolfe et al. (2016)[9], but has been updated based on the upper boundary of the Hauterivian, dated to 125.77 Ma according to the updated International Chronostratigraphic Chart (v2026/06)[13]. The maximum age is as specified for Node 8.

#### Stem-Embioptera

*Alexarasnia rossica* Gorochov, 2011[28]

**Justification**. The phylogenetic justification of this species as a stem-Embioptera was provided by Evangelista et al. (2019)[23]. The minimum age constraint follows Evangelista et al. (2019)[23]. The maximum age is as specified for Node 8.

#### Crown-Orthoptera / stem-Ensifera

*Raphogla rubra* Béthoux, Nel, Lapeyrie, Gand & Galtier, 2002[29]

**Justification**. The phylogenetic justification of this species as a stem-Ensifera was provided by Evangelista et al. (2019)[23]. The minimum age constraint follows Wolfe et al. (2016)[9], but has been updated based on the upper boundary of the Kungurian, dated to 274.4 Ma ± 0.4 Myr according to the updated International Chronostratigraphic Chart (v2026/06)[13], providing a minimum age of 274 Ma. The maximum age is as specified for Node 8.

#### Stem-Grylloblattodea

*Plesioblattogryllus magnificus* Huang, Nel & Petrulevičius, 2008[30]

**Justification**. The phylogenetic justification of this species as a stem-Grylloblattodea was formally assessed by Cui et al. (2024)[31]. The minimum age constraint follows Wolfe et al. (2016)[9] on the age justification of Daohugou locality, which is defined at 158.1 Mya and the maximum age is as specified for Node 8.

*Note*: The systematic placement of *Juramantophasma sinica* Huang, Nel, Zompro & Waller, 2008[32] as stem-Mantophasmatodea (hence crown-Xenonomia) follows Evangelista et al. (2019)[23]. Mantophasmatodea and Grylloblattodea were consistently recovered as sister groups across all topologies in our analyses. Therefore, *J. sinica* would constrain the same divergence node as Node 15, given their identical ages, without providing an additional temporal constraint. We therefore did not include this species as a separate calibration fossil.

#### Crown-Plecoptera / stem-Arctoperlaria

*Palaeotaeniopteryx elegans* Sharov, 1961[33]

**Justification**. *Palaeotaeniopteryx elegans* was considered a stem-Plecoptera by Evangelista et al. (2019)[23], but was not used as a calibration fossil because it is younger than *Qilianiblatta namurensis* (stem-Dictyoptera). However, Evangelista et al. (2019) also acknowledged the possibility that *P. elegans* belongs to stem-Antarctoperlaria, which would place it within crown-Plecoptera. Our ongoing comparative study of wing venation in antarctoperlarian taxa indicates that Antarctoperlaria retains a plesiomorphic venational condition, supporting the placement of *P. elegans* at least within stem-Arctoperlaria, and thus within crown-Plecoptera. The minimum age constraint follows Wolfe et al. (2016)[9] on the age justification of Kuznetsk Basin, but has been updated based on the upper boundary of the Roadian, dated to 266.9 Ma ± 0.4 Myr according to the updated International Chronostratigraphic Chart (v2026/06)[13], providing a minimum age of 266.5 Ma. The maximum age is as specified for Node 8.

#### Stem-Plecoptera

*Gulou carpenteri* Béthoux, Cui, Kondratieff, Stark & Ren, 2011[34]

**Justification**. The phylogenetic justification of this species as a stem-Plecoptera was discussed by Evangelista et al. (2019)[23]. However, it was not used as a calibration because its identification is not based on an autapomorphic character state and also because it was considered contemporaneous to *Qilianiblatta namurensis* (stem-Dictyoptera), thus would not provide an additional temporal constraint under their topology. In our analysis, we recovered and tested various topologies under which the relative phylogenetic positions of these taxa differ from those assumed by Evangelista et al. (2019)[23]. We therefore retain *G. carpenteri* as a potential calibration fossil for stem-Plecoptera and apply this constraint only to topologies for which it is phylogenetically appropriate. The age is as specified for Node 11.

#### Stem-Hemiptera

*Protoprosbole straeleni* Laurentiaux, 1952[35]

**Justification**. *Protoprosbole straeleni* was considered an early hemipteran lineage outside the major suborders by Szwedo (2017)[36]. However, Boderau et al. (2026)[37] proposed its placement within crown-Hemiptera (stem-Auchenorrhyncha) based on a reassessment of wing venation. In our analysis, as Hemiptera is represented by only a single extant species, we therefore use *P. straeleni* to calibrate the divergence between Hemiptera and its sister group. The minimum age constraint follows Wolfe et al. (2016)[9] based on the age justification for the fossil-bearing strata of the Charleroi Coal Basin, with a minimum age of 319.9 Ma. The maximum age is as specified for Node 8.

#### Stem-Coleoptera

*Coleopsis archaica* Kirejtshuk, Poschmann & Nel, 2014[38]

**Justification**. *Coleopsis archaica* was described by Kirejtshuk et al. (2014)[38] as one of the earliest known beetles, based on its characteristic elytral venation. Its phylogenetic placement within stem-Coleoptera was further supported by Schädel et al. (2022)[39], who re-examined the fossil using Reflectance Transformation Imaging (RTI) and assessed its phylogenetic position. We therefore use *C. archaica* to calibrate the divergence between Coleoptera and its sister group. *Coleopsis archaica* was discovered from the Humberg Bed of the Meisenheim Formation in Germany, which was considered to be Asselian or possibly earliest Sakmarian in age by Kirejtshuk et al. (2014)[38]. We therefore use the upper boundary of the Sakmarian as a conservative minimum age constraint, dated to 290.10 Ma ± 0.26 Myr according to the International Chronostratigraphic Chart (v2026/06)[13], providing a minimum age of 289.84 Ma. The maximum age is as specified for Node 8.

#### Stem-Diptera

*Grauvogelia arzvilleriana* Krzemiński, Krzemińska & Papier,1994[40]

**Justification**. *Grauvogelia arzvilleriana* represents one of the oldest known fossil records of Diptera[40]. The phylogenetic justification of this species as a stem-Psychodomorpha (i.e., crown-Diptera) was provided by Wolfe et al. (2016)[9], following the morphological phylogenetic analysis of Blagoderov et al. (2007)[41]. As Diptera is represented by only a single extant species in our tree, we therefore use *G. arzvilleriana* to calibrate the divergence between Diptera and its sister group. The minimum age constraint follows the approach of Wolfe et al. (2016)[9] on the age justification of the Grès-a-Voltzia Formation, but has been updated based on the uppermost boundary of the Anisian, dated to 241.464 Ma ± 0.28 Myr according to the updated International Chronostratigraphic Chart (v2026/06)[13], providing a minimum age of 241.184 Ma. The maximum age is as specified for Node 8.

### Supplementary Table legends

Supplementary Table 1. Taxon sampling, transcriptomic data sources and BUSCO completeness statistics.

Supplementary Table 2. Reference clans used for gene tree screening with Clan_Check.

Supplementary Table 3. Bipartitions recovered in the maximum-likelihood trees and the Misof et al. (2014) topology. Presence of each bipartition in the seven candidate topologies and its ultrafast bootstrap support in the LG+F+C60+G4 analyses of the three datasets.

Supplementary Table 4. Approximately unbiased tests of candidate topologies. p-AU values for seven candidate topologies tested with the 122-, 332- and 537-gene datasets under the LG+F+C60+G4 model.

Supplementary Table 5. Stage I: effects of gene set, topology, substitution model and clock model. Posterior ages of key nodes and the wing-acquisition window in 18 unpartitioned analyses. Sheets: Ages; Matched comparisons.

Supplementary Table 6. Stage II: effects of calibration strategy. Posterior ages of key nodes and the wing-acquisition window in unpartitioned analyses differing in calibration settings. Sheets: Pterygota maximum; Root maximum; Effective priors; Calibration ablation; Matched comparisons.

Supplementary Table 7. Stage III: effects of partitioning and fossil minimum bounds. Posterior ages, precision and consistency with fossil calibrations in 16 analyses of the 332-gene dataset differing in partitioning scheme, fossil minimum bounds, rate prior and clock model. Sheets: Partitioning schemes; Calibration consistency; Matched comparisons.

Supplementary Table 8. Effective priors and posteriors of key nodes and the wing-acquisition window. Overlap and contraction between effective prior and posterior distributions in 68 analyses.

Supplementary Table 9. Settings, posterior ages of key nodes, the wing-acquisition window and convergence of all dating analyses. The 61 dating analyses of Fig. 2a. Sheets: All analyses; ESS of all nodes; Main analysis, all nodes.

Supplementary Table 10. Branch-specific substitution rates in the main analysis. Rates, relative rates and percentiles of all 120 branches for each partition and for all partitions combined.

Supplementary Table 11. MEDUSA diversification-rate shifts. Percentage of 100 posterior trees with a diversification-rate shift on each clade under the Yule model for each of the 61 dating analyses, and rate shifts under the Yule and mixed models in the main analysis. Sheets: Shift frequency, all analyses; Yule vs mixed.

Supplementary Table 12. Species richness, ages and richness limits of hexapod orders and major clades. Described species richness, crown and stem ages, and richness relative to expectation under two relative extinction rates.

15 Whitfield, R. P. Notice of new forms of fossil crustaceans from the Upper Devonian rocks of Ohio, with descriptions of new genera and species. *American Journal of Science* **3**, 33-42 (1880).

16 Carpenter, G. H. & Swain, I. in *Proceedings of the Royal Irish Academy. Section B: Biological, Geological, and Chemical Science.* 61-67 (JSTOR).

17 Scourfield, D. J. On a New Type of Crustacean from the Old Red Sandstone (Rhynie Chert Bed, Aberdeenshire)-Lepidocaris rhyniensis, gen. et sp. nov. *Philosophical Transactions of the Royal Society of London. Series B, Containing Papers of a Biological Character* **214**, 153-187 (1926).

18 Hirst, S. & Maulik, S. On some arthropod remains from the Rhynie chert (Old Red Sandstone). *Geological Magazine* **63**, 69-71 (1926).

19 Petrulevičius, J. F. & Gutiérrez, P. R. New basal Odonatoptera (Insecta) from the lower Carboniferous (Serpukhovian) of Argentina. *Arquivos Entomolóxicos* (2016).

20 Brodie, P. B. Notice on the discovery of a dragon-fly and a new species of Leptolepis in the upper Lias near Cheltenham, with a few remarks on that formation in Gloucestershire. *Quarterly Journal of the Geological Society* **5**, 31-37 (1849).

21 Rehn, A. C. Phylogenetic analysis of higher-level relationships of Odonata. *Systematic Entomology* **28**, 181-240 (2003).

22 Fleck, G. *et al.* in *Annales de la Société entomologique de France.* 55-93 (Taylor & Francis).

23 Evangelista, D. A. *et al.* An integrative phylogenomic approach illuminates the evolutionary history of cockroaches and termites (Blattodea). *Proceedings of the Royal Society B: Biological Sciences* **286**, 20182076 (2019).

24 Peng, A.-C., Roques, P., Nel, A. & Boderau, M. Dating the origin age of earwigs: impact of the earliest record of stem-group Dermaptera (Insecta: Protelytroptera) based on Bayesian inferences from the fossil record. *Journal of Systematic Palaeontology* **24**, 2710171 (2026).

25 Zhang, Z., Schneider, J. W. & Hong, Y. The most ancient roach (Blattodea): a new genus and species from the earliest Late Carboniferous (Namurian) of China, with a discussion of the phylomorphogeny of early blattids. *Journal of Systematic Palaeontology* **11**, 27-40 (2013).

26 Trümper, S. *et al.* Age and depositional environment of the Xiaheyan insect fauna, embedded in marine black shales (Early Pennsylvanian, China). *Palaeogeography, Palaeoclimatology, Palaeoecology* **538**, 109444 (2020).

27 Jarzembowski, E. A. An early Cretaceous termite from southern England (Isoptera: Hodotermitidae). *Systematic Entomology* **6**, 91-96 (1981).

28 Gorochov, A. V. A new, enigmatic family for new genus and species of Polyneoptera from the Upper Permian of Russia. *ZooKeys*, 131 (2011).

29 Béthoux, O., Nel, A., Lapeyrie, J., Gand, G. & Galtier, J. *Raphogla rubra* gen. n., sp. n., the oldest representative of the clade of modern Ensifera (Orthoptera: Tettigoniidea & Gryllidea) (Lodève Permian basin, France). *European Journal of Entomology* **99**, 111-116 (2002).

30 Huang, D.-Y., Nel, A. & Petrulevičius, J. F. New evolutionary evidence of Grylloblattida from the Middle Jurassic of Inner Mongolia, north-east China (Insecta, Polyneoptera). *Zoological Journal of the Linnean Society* **152**, 17-24 (2008).

31 Cui, Y. *et al.* A winged relative of ice-crawlers in amber bridges the cryptic extant Xenonomia and a rich fossil record. *Insect Science* **31**, 1645-1656 (2024).

32 Huang, D.-y., Nel, A., Zompro, O. & Waller, A. Mantophasmatodea now in the Jurassic. *Naturwissenschaften* **95**, 947-952 (2008).

33 Sharov, A. G. Otryad Plecoptera (Order Plecoptera) *in* Paleozojskoe nasekomye Kuznetskovo bassejna (Paleozoic insects from Kuznetsk basin). *Trudy Paleontologicheskogo instituta, Akademiya Nauk SSSR* **85**, 225-234 (1961).

34 Béthoux, O., Cui, Y., Kondratieff, B., Stark, B. & Ren, D. At last, a Pennsylvanian stem-stonefly (Plecoptera) discovered. *BMC Evolutionary Biology* **11**, 248 (2011).

35 Laurentiaux, D. & Houilleres, A. p. l. E. d. l. P. e. d. l. S. Découverte d'un Homoptére Prosboloïde dans le Namurien belge. *(No Title)* (1952).

36 Szwedo, J. The unity, diversity and conformity of bugs (Hemiptera) through time. *Earth and Environmental Science Transactions of the Royal Society of Edinburgh* **107**, 109-128 (2016).

37 Boderau, M. *et al.* Carboniferous fossils enlighten the systematics and evolution of Hemiptera. *Papers in Palaeontology* **12**, e70073 (2026).

38 Kirejtshuk, A. G., Poschmann, M., Prokop, J., Garrouste, R. & Nel, A. Evolution of the elytral venation and structural adaptations in the oldest Palaeozoic beetles (Insecta: Coleoptera: Tshekardocoleidae). *Journal of Systematic Palaeontology* **12**, 575-600 (2014).

39 Schädel, M., Yavorskaya, M. & Beutel, R. The earliest beetle† Coleopsis archaica (Insecta: Coleoptera)–morphological re-evaluation using Reflectance Transformation

Imaging (RTI) and phylogenetic assessment. *Arthropod Systematics & Phylogeny* **80**, 495-510 (2022).

40 Krzeminski, W., Krzeminska, E. & Papier, F. *Grauvogelia arzvilleriana* sp. n. the oldest Diptera species (Lower/Middle Triassic of France). *Acta Zoologica Cracoviensia* **37**, 95-99 (1994).

41 Blagoderov, V., Grimaldi, D. A. & Fraser, N. C. How time flies for flies: diverse Diptera from the Triassic of Virginia and early radiation of the order. *American Museum Novitates* **2007**, 1-39 (2007).
